# Dyskerin-associated factors influence telomerase activity, photosynthetic performance, and reproduction in *Arabidopsis thaliana*

**DOI:** 10.64898/2026.12.18.775130

**Authors:** Jiří Rudolf, Anna Rudolfová, Kristína Mlynárová, Anna Kromerová, Tereza Vrána Přerovská, Alžbeta Kusová, Gabriela Lochmanová, Zbyněk Zdráhal, Jakub Dolata, Jiří Fajkus, Petra Procházková Schrumpfová

**Affiliations:** CEITEC (Central European Institute of Technology), Masaryk University, Brno, Czech Republic; National Centre for Biomolecular Research, Faculty of Science, Masaryk University, Brno, Czech Republic; Department of Gene Expression, Institute of Molecular Biology and Biotechnology, Faculty of Biology, Adam Mickiewicz University, Poznań, Poland

## Abstract

The dyskerin complex is a conserved ribonucleoprotein machinery involved in RNA pseudouridylation, ribosome biogenesis, and telomerase function, yet the composition and functional specialization of its associated factors remain incompletely understood in plants. Here, we combined affinity purification-mass spectrometry with genetic, biochemical, and phenotypic analyses to characterize dyskerin-associated factors in *Arabidopsis thaliana*. Proteomic profiling identified conserved H/ACA ribonucleoprotein components and assembly factors, including NOP10, NHP2, GAR1, and NAF1, alongside additional associated proteins, including TCAB1, nucleolin, and fibrillarin. Enrichment of telomerase RNA and co-purification of enzymatically active telomerase established an association between dyskerin and the active plant telomerase complex. Mutant analyses revealed distinct contributions of individual dyskerin-associated factors to telomere homeostasis, plant development and reproduction, and photosynthetic performance. Whereas disruption of NAF1 reduced telomerase activity, TCAB1 deficiency increased telomerase activity and the abundance of telomerase RNA and TERT transcripts and resulted in longer telomeres. Homozygous mutants of *dyskerin*, *nop10*, and *nhp2* could not be recovered, and heterozygous mutants exhibited reproductive defects. Analysis of three independent *nhp2* alleles and reciprocal crosses revealed that impaired reproductive success was predominantly attributable to female gametophyte defects occurring prior to fertilization. In contrast to heterozygous *dyskerin*, *nop10*, and *nhp2* mutants, homozygous *gar1-1*, *naf1*, and *tcab1* mutants exhibited distinct alterations in rosette development, pigmentation, and photosystem II quantum yield. Together, our findings reveal functional specialization among conserved dyskerin-associated factors in plants, identify NHP2 as a critical determinant of female gametophyte development, and establish TCAB1 as a regulator of telomerase homeostasis.

## Introduction

The dyskerin complex is a highly conserved RNA pseudouridine synthase that functions within H/ACA ribonucleoprotein (RNP) complexes in eukaryotes and *Archaea*. In eukaryotes, these complexes contribute to RNA modification and ribosome biogenesis, and in mammals, dyskerin and its associated proteins also play essential roles in telomerase biogenesis and function (Kiss et al. 2010; Czekay and Kothe 2021; Garus and Autexier 2021). Dyskerin belongs to pseudouridine synthases (PUS). In humans, pseudouridylation is facilitated by 13 pseudouridine synthases, isomerising uridines to pseudouridines; there are even more PUS in plants, for instance, 20 in *Arabidopsis thaliana* (Xie et al. 2022). Pseudouridylation contributes to RNA stability, processing, and function and has emerged as an important layer of posttranscriptional regulation in plant development (Li et al. 2025), representing an intriguing target of plant epitranscriptomics, physiology, and stress response studies. Unlike stand-alone pseudouridine synthases, dyskerin catalyzes RNA pseudouridylation through a guide RNA-dependent mechanism involving H/ACA RNAs and the associated proteins NOP10, NHP2, and GAR1 (Wang and Meier 2004; Guillen-Angel and Roignant 2024).

In mammals, dyskerin and its associated proteins participate in the maturation of telomerase RNA (TR) (Garus and Autexier 2021). Telomerase is a ribonucleoprotein (RNP) complex, which compensates for the loss of incompletely replicated telomere repeats by their synthesis at chromosome ends *via* reverse transcription. Its catalytic core, in mammals as well in plants comprises two subunits: telomerase reverse transcriptase (TERT) and TR, which provides the template for telomeric repeat synthesis (Greider and Blackburn 1987, 1989; Fajkus et al. 1996; Fajkus and Fajkus 2025). Human TR has a bilobed structure with pseudoknot and the H/ACA box (Ghanim et al. 2024). The H/ACA domain is recognised by dyskerin complex heterotetramer formed by dyskerin, NOP10, NHP2 and NAF1, which is subsequently replaced by GAR1 during RNP maturation, while TCAB1 facilitates telomerase localization to Cajal bodies. In humans, TCAB1 also influences regional RNA folding, intracellular trafficking between the nucleus and nucleolus (Chen et al. 2018; Klump et al. 2023). TCAB1 absence, as well as absence of dyskerin, NOP10 and NHP2 homologues, reduces the levels of TR, which suggests that these components play a role in TR stability (Takeda et al. 2025). In mammals, there were further proteins described to be linked to telomere- or pseudouridylation-related processes, such as coilin, nucleolin or fibrillarin (Khurts et al. 2004; Kiss et al. 2006; Broome and Hebert 2013).

The dyskerin homologue in plants (also known in *A. thaliana* as CBF5 or NAP57) has been described previously as a conserved component of the plant telomerase RNP complex. Plant dyskerin localizes in nucleoli and Cajal bodies (Lermontova et al. 2007) and is linked to active telomerase RNP particles in an RNA-dependent manner (Kannan et al. 2008; Fajkus et al. 2019). Plant dyskerin also interacts with non-core proteins NAF1 (Yang et al. 2002; Lermontova et al. 2007) and structurally similar proteins GAR1-1 and GAR1-2, which are two nucleolus-localised paralogs in *A. thaliana* (Pendle et al. 2005; Lermontova et al. 2007). Despite the lack of an H/ACA binding motif within *A. thaliana* TR, dyskerin binds *in vitro* to its three-way junction (TWJ) region and positively influences the processivity of the telomerase enzyme (Song et al. 2021). Thus, despite the evolutionary conservation of dyskerin, the structural divergence of telomerase RNA between plants and mammals raises the question of whether the functions of dyskerin-associated factors in telomerase biogenesis and regulation are similarly conserved. Dyskerin homozygous mutants are non-viable, and heterozygous mutants show a reduced seed set. However, heterozygous plants do not differ from wild-type (WT) plants’ growth and development in several generations, with telomere lengths comparable to WT (Kannan et al. 2008). These observations raise the question of whether the developmental functions of dyskerin and its associated factors are dependent on or distinct from their roles in telomere maintenance.

NOP10 in *A. thaliana* is required for female gametophyte formation and affects male gametophytes, since it is expressed mainly in seedlings and reproductive tissues – ovules, pollen (Li et al. 2018). The *nop10(+/-)* fails to generate a mature mutant female gametophyte. The major defects emerge post-meiotically, as the mutant can generate egg cells, synergids, antipodes, and polar cells, but the polar cells fail to merge into one central cell. This opens the speculation that the major effect is not connected to egg cell fertilisation but to central cell development, which should normally produce endosperm.

In plants, NHP2 has been implicated in RNA pseudouridylation and potentially in small RNA-associated pathways linked to reproductive development (Herridge et al. 2025). However, whether NHP2 is required for gametophyte development and successful reproduction remains unknown. More broadly, the extent to which individual dyskerin-associated factors contribute to vegetative and reproductive development remains poorly understood.

Although TCAB1 contributes to telomerase biogenesis, intracellular trafficking, and activity in mammals, its functional contribution to telomerase regulation in plants remains largely unexplored. Given the structural differences between plant and mammalian telomerase RNAs, whether TCAB1 fulfils analogous functions in plants remains an open question. Other plant homologues of human telomerase-associated proteins in plants, such as nucleolin 1 (NUC1), fibrillarin, and coilin, may also contribute to telomere maintenance in plants (Collier et al. 2006; Pontvianne et al. 2016; Fulnečková et al. 2022). In *A. thaliana*, *nuc1* mutants exhibit shorter telomeres, supporting a potential role for NUC1 in telomere maintenance, whereas telomere shortening was not observed in *nuc2* (Pontvianne et al. 2016). *A. thaliana* encodes two fibrillarin proteins, Fib1 and Fib2, which are associated with the nucleolus and Cajal bodies (Barneche et al. 2000). Coilin is essential for nucleolar-associated Cajal bodies formation in *A. thaliana* (Collier et al. 2006). Notably, a mass spectrometry analysis of coilin protein interactors identified TCAB1, NOP10, and NUC1 among its interacting proteins (Kanno et al. 2023).

Here, we investigated the composition and functional specialization of dyskerin-associated factors in *A. thaliana* by combining affinity purification–mass spectrometry with genetic, biochemical, and phenotypic analyses. We identified a conserved set of dyskerin-associated proteins and demonstrated the association of dyskerin with enzymatically active telomerase. Characterization of corresponding mutants revealed distinct contributions of individual components to vegetative development, photosynthetic performance, reproduction, and telomerase homeostasis. In particular, we identified a critical role for NHP2 in female gametophyte development. Furthermore, whereas NAF1 deficiency reduced telomerase activity, loss of TCAB1 increased telomerase activity and the abundance of telomerase RNA and TERT transcripts and resulted in longer telomeres. Together, our findings reveal distinct developmental and telomerase-related functions of conserved dyskerin-associated factors and identify TCAB1 as a regulator of telomerase homeostasis in plants.

## Materials and Methods

### Plant lines and their cultivation

Seeds were sterilized with 1 ml of 70% ethanol for 1 min. Seeds were dried on filter paper and sown on a 10 cm square Petri dish on ½ MS agar medium (0.22% Murashige and Skoog Basal Salt Mixture (Duchefa, Haarlem, The Netherlands); 1% sucrose; 0.8% plant agar (Duchefa); 1 M NaOH for pH = 5.8 adjustment). The seeds were subjected to stratification in the dark at 4 °C for 48 h and then positioned vertically in controlled long-day conditions: 16/8 h day/night photoperiod, 21 °C, light intensity 150 μmol·m^−2^·s^−1^.

The lines used were: WT (Col-0), *tr* (SALK_076745), proNHP2:NHP2-EGFP (Herridge, 2025), pro35S:dyskerin-EYFP (Lermontova et al. 2007), TCSn::GFP (Zürcher et al. 2013), *gar1-1* (GK-055G12), *gar1-2* (SALK_030147.47.70.X), *naf1* (SALK_013589), *nhp2-1* (SALK_031874), *nhp2-2* (SALKseq_60447), *nhp2-3* (SAIL_1274_A06), *nop10* (SALK_004709), *dyskerin* (SALK_031065.55.75.x), *tcab1* (SALK_010802).

### Dyskerin-EYFP pull-down

The procedure was performed based on Herridge et al. 2025. Four replicates with dyskerin-YFP seedlings and four replicates of TCSn::GFP (synthetic promoter Two-Component Signalling sensor new; a GFP-containing control) were prepared. Shortly, 1 g of tissue from 7-day-old seedlings for each replicate was ground to powder in a mortar with liquid nitrogen. The powder was resuspended in 2.5 ml lysis buffer (50 mM Tris-Cl pH 8.0, 50 mM NaCl, 1% Triton X-100, 1 µg/µl Leupeptin, 1 µg/µl Pepstatin A, 0.1 mM phenylmethylsulfonyl fluoride) and rotated at 4 °C for 30 min. The cell debris was removed by centrifugation twice at 16 000 *g* at 4 °C for 10 min, and the supernatant was transferred into a new tube. The samples were incubated while rotating at 4 °C for 30 min with 30 µl ChromoTek Binding Control Magnetic Agarose Beads (Proteintech) prewashed in lysis buffer, put on a magnetic stand, and then the supernatant was transferred to a new tube. It was incubated for 1 h with 30 µl GFP-Trap beads, which were prewashed three times with 200 µl of lysis buffer. Then, the tubes were put on a magnetic stand, and the supernatant was removed. The beads were washed once on a magnetic stand with 300 µl washing buffer (50 mM Tris-Cl pH 7.5, 0.1% Triton X-100) and then three times with washing buffer without Triton. The beads were resuspended in 50 µl of Triton-less washing buffer and kept on ice.

### On-bead digestion prior to LC-MS/MS

Proteins were subjected to on-bead digestion, including reduction and alkylation, according to a previously published procedure (Hubner et al. 2010). Briefly, the beads were incubated in 25 μl of digestion solution I (50 mM Tris-HCl pH 7.5, 2 M urea, 5 µg/ml SoluTrypsin Dimethylated, 1 mM dithiothreitol) in a thermomixer at 30 °C and 400 rpm for 30 min, then magnetically separated, and the supernatant was transferred into a new tube. The beads were resuspended in 50 μl of digestion solution II (50 mM Tris-HCl pH 7.5, 2 M urea, 5 mM iodoacetamide), and after magnetic separation, the supernatant was combined with the previous digest. This mixture was then incubated at 32 °C and 400 rpm overnight, protected from light. The digestion was stopped by adding 1 µl of trifluoroacetic acid. Samples were desalted using C18 Spin tips followed by complete evaporation. Then, SP2 purification was performed: fifteen µL of 50mM ammonium bicarbonate were added to the tube, then 6 µl of SP2 beads and 399 µl of acetonitrile (ACN) were added. The mixture was allowed to settle for 5 min; the beads were magnetically separated, and the supernatant was removed. After two washes with ACN, the elution was performed with 54 µl of 2% ACN. The supernatant was collected and acidified with 1% formic acid.

### LC-MS/MS analysis

LC-MS/MS analyses of peptide mixtures were done using an UltiMate 3000 RSLCnano system (Thermo Fisher Scientific) connected to a timsTOF Pro mass spectrometer (Bruker). Before LC separation, tryptic digests were online concentrated and desalted using a trapping column (Acclaim PepMap 100 C18, dimensions 300 μm ID, 5 mm long, 5 μm particles, Thermo Fisher Scientific). The trap column was then washed with 0.1% TFA and the peptides were eluted in backflush mode from the trapping column onto an analytical column (Aurora C18, 75μm ID, 250 mm long, 1.7 μm particles, Ion Opticks) by 80 min gradient program (flow rate 150 nl.min^-1^, 3-42% of mobile phase B; mobile phase A: 0.1% FA in water; mobile phase B: 0.1% FA in 80% ACN) followed by a system wash using 80% of mobile phase B. Equilibration of the trapping column and the analytical column was done before sample injection to sample loop. The analytical column was installed in the Captive Spray ion source (Bruker; temperatures set to 50 °C) according to the manufacturer’s instructions. Spray voltage and sheath gas were set to 1.4 kV and 1, respectively. MSn data were acquired in data-independent acquisition (DIA) mode with a base method m/z range of 100-1700.

### Database searches and evaluation of dyskerin interactors

DIA data were processed in DIA-NN (version 1.9.2) in library-free mode against the UniProtKB protein database for *A. thaliana* (version 2016-07, number of protein sequences: 27,060) and the in-house dyskerin database (version 2025-01, number of protein sequences: 3). Trypsin/P enzyme with 1 allowed missed cleavage and peptide length 7-30 were set during the library preparation. False discovery rate (FDR) control was set to 1%. MS1 and MS2 accuracies, as well as scan window parameters, were set based on the initial test searches (median value from all samples ascertained parameter values). The MBR was switched on.

Protein MaxLFQ intensities reported in the DIA-NN main report file were further processed using the software container environment (https://github.com/OmicsWorkflows), version 4.7.7a. The processing workflow covered the removal of low-quality precursors, precursor intensities normalization by the loessF algorithm, protein group MaxLFQ intensities calculation and log_2_ transformation, and differential expression analysis using the LIMMA statistical test – proteins with adjusted p-value <0.05 and fold change >5 were considered as potential interacting partners of dyskerin.

### Germination assay

Germination assay was performed on ½ MS without sucrose, with 4 °C stratification of seeds. The plants were observed for 5 days after being put into 21/18 °C 16/8 h light regime. Kaplan-Meier model was fitted using the package survival (Therneau et al. 2026) as Surv(Day, Germination event) ∼ Gene_*effect +* allele_effect.

### Mutant resistance assay

The assay was performed on ½ MS without sucrose with selection agent (kanamycin 25 mg/l; BASTA 15 mg/l). Seeds were stratified (4 °C). The plates were put into 22/18 °C, 16/8 h light regime. The germinating seedlings were monitored and counted after a clearly distinguishable phenotype occurred (pale cotyledons).

### Seed setting

The siliques of the main stem were used for seed setting. The siliques of similar age (based on count from top of inflorescence) were collected, stored in water to limit desiccation, and subsequently dissected. For statistics, a Generalized Linear Model (GLM) with a Poisson distribution was utilised via package *lme4* (Bates et al. 2026) to model gene- and allele-specific effects. Emmeans post-hoc and Benjamini–Hochberg (BH) correction were applied (Lenth et al. 2026).

### Seed yield

Total seed yield was collected from 1 plant per pot under 21/18 °C, 16/8 h light regime cultivation. The plants were put in paper bags when the first siliques started to maturate and then left for complete ripening in a low-water regime.

### Aniline blue staining

Aniline blue pollen tube staining was performed as described by Liu and Meinke 1998; Billey et al. 2021. For statistics, GLM with a negative binomial distribution was utilised (package lme4) to model gene- and allele-specific effects. Negative binomial, Poisson, and normal distribution-based models were compared using BIC and AIC, and negative binomial was selected as best performing. The model was built as *per_silique*_*value ∼ Father*Mother,* aiming to distinguish parental contribution of each allele. For general gene effect statistics, all three alleles were joined into a single *nhp2* mutant gamete category. Post-hoc tests were calculated using emmeans compared to ♂ WT or ♀ WT. Bonferroni correction was applied, trying to limit weak effects.

### GFP imaging

The GFP signal of proNHP2:NHP2-GFP (Herridge et al. 2025) was acquired on 7-day-old seedlings or dissected pistils/siliques in MS solution on a Zeiss LSM 700 confocal microscope.

### Semi-automated phenotyping

The experiment was performed similarly to Ebrahimi Naghani et al. 2024. 20 plants per genotype were planted and genotyped if acquired from heterozygous lines. Homozygous lines were selected from two different parent plants to limit parent-based effects. The *nhp2-1* allele was used for this experiment. Sterilised stratified seeds were sown in pots (70 mm × 70 mm × 65 mm, Poppelman TEKU, Germany) containing 65 g of freshly sieved soil (Substrate 2, Klasmann-Deilmann GmbH, Germany), watered with 10 ml of water per pot, and grown without imaging for 10 days, aiming for first true leaf emergence. All plants were then transferred to a climate-controlled growth chamber (FS-WI, PSI, Czech Republic; 21/18 °C; 16/8 h). Plants were screened 3, 7, and 10 days after. The analysed traits involved morphology and RGB analysis (Awlia et al. 2016; Pavicic et al. 2017) and chlorophyll fluorescence measurement using the PlantScreen™ Compact System. Raw data were automatically processed using the PlantScreen™ Analyzer software (PSI, Czech Republic).

Scaled (Pearson-based) principal component analysis (PCA) was performed using *factoextra* (Kassambara et al. 2026). Linear discriminant analysis (LDA) was calculated separately for heterozygous and homozygous mutants using *MASS* (Ripley et al. 2025) and *plotly* (Sievert et al. 2026) packages for depiction of three-dimensional LDA plots. Random forest using 1000 trees was used for feature importance estimation with packages *randomForest* and *caret* (Breiman et al. 2024; Kuhn et al. 2024). The training dataset involved 80% of the data points. The remaining 20% was used for testing and were not presented to the model during the training process. The variable importance measure (VIP package) was utilised. The performance of the model on test data (Accuracy) was compared to the No Information Rate (NIR; predicting the most common genotype) and only models significantly better than NIR were used for feature importance estimation.

As a control of consistency and potential overfitting, models with the same hyperparameter settings were also trained on randomised datasets to detect the importance score threshold. This may serve as an overfitting control, as the randomised dataset should not involve any meaningful information for genotype separation, and the scores reported by the model, which was trained on such randomised dataset, should be low.

The line graphs for single variables were generated using *ggplot2* (Wickham et al. 2026). Locally estimated scatterplot smoothing (LOESS) regression was applied using the *ggsmoth* LOESS implementation, showing confidence bands of the regression.

### Terminal Restriction Fragments analysis

Genomic DNA was isolated from 7-day-old seedlings (Dellaporta et al. 1983). Analysis of telomere lengths was performed by the terminal restriction fragments (TRF) method as in Fojtová et al. 2015; 5 μg of DNA were digested with *Mse*I (NEB) and separated by electrophoresis on a 0.8% (w/v) agarose gel. Then it was transferred onto a nylon membrane and Southern-hybridized with a telomeric probe radioactively labelled by random priming using alpha-^32^P-dATP and DecaLabel DNA Labelling Kit and synthesized by non-template PCR (Ijdo et al. 1991; Adamusová et al. 2020). Hybridization signals were visualized with phosphoimager FLA 7000 (FujiFilm) and analysed by the WALTER toolset (Lyčka et al. 2021).

### Telomere Repeat Amplification Protocol (TRAP) and analysis of reaction products

Preparation of protein extracts from 7-day-old plant seedlings and TRAP assays were performed as described previously (Fajkus et al. 1998, 2019), using TELPR and CAMV primers and a 50 ng/μl protein extract dilution. For the TRAP assay, the following mixture was prepared: 17.25 μl water, 5 μl Q5 buffer, 0.5 μl 10 mM dNTPs, 0.5 μl 10 mM TELPR, 0.5 μl 10 mM CAMV, 0.25 μl Q5 Hot Start High-Fidelity DNA Polymerase, and 1 μl diluted protein extract. The programme on the ProFlex PCR System was performed as follows: 26 °C/45 min, 95 °C/5 min, 35x 98 °C/10 s + 65 °C/30 s + 72 °C/30 s, 72 °C/5 min. Products were analysed by electrophoresis on a 12.5% polyacrylamide gel and visualized by staining with GelStar Nucleic Acid Gel Stain (Lonza) and FUSION FX gel imager (Vilber Lourmat).

The quantitative version of the TRAP assay was performed as described in Herbert et al. 2006 using FastStart SYBR Green Master (Roche) and TS21 and TELPR primers. Samples were analysed in triplicate of three mutant lines in a 20 μl reaction mix. C_t_ values were determined using Rotorgene6000 (Qiagen) software and relative telomerase activity was calculated by the ΔC_t_ method (Pfaffl 2004).

### Pull-down followed by TRAP

Telomerase extract was obtained as described previously (Fajkus et al. 1998) with slight modifications; in the beginning, 1 g of 7-day-old seedlings was ground in mortar per sample (WT and dyskerin::EYFP) and resuspended in 4 ml buffer W (50 mM Tris-acetate pH 7.5, 5 mM MgCl2, 100 mM K-glutamate, 20 mM triethylene glycol diamine tetraacetic acid pH 8, 1.5 % polyvinylpyrrolidone, 10 % glycerol, 1 mM dithiothreitol, 0.1 mM phenylmethylsulfonyl fluoride, 0.6 mM vanadyl ribonucleoside complex, 1 µg/ml Pepstatin A, 2 µg/ml Leupeptin), finally obtaining 150 μl of telomerase extract. After the last step, a “non-pull-down” 50 ng/μl dilution was prepared, and the TRAP reaction was performed immediately as described in the previous section. Non-diluted telomerase extract was used. 20 μl GFP-Trap beads per sample were equilibrated three times using 250 μl of buffer W each time. The beads were collected using a magnetic stand, and the supernatant was removed. After the last equilibration wash, the beads were resuspended in 50 μl of buffer W. The extract was added to the beads and incubated for 2 h at 4 °C on a rotator. The beads were collected on a magnetic stand, and the unbound fraction was moved into a separate tube. The beads were resuspended in 250 μl of buffer W and transferred to a fresh precooled 1.5 ml low adhesion tube. They were washed three times, 5 min on a rotator at 4 °C, and then they were resuspended in 150 µl W buffer. TRAP reaction was immediately performed for bound and unbound samples. All TRAP assay products were visualised as described in the previous section.

### Quantitative real-time PCR

Reverse transcription was performed with M-MuLV Reverse Transcriptase (NEB) according to the manufacturer’s instructions. The resulting cDNA was diluted two times before use. RT-qPCR was performed using a Rotor-Gene 6000 instrument as follows: hold 94 °C/15 min; 35 cycles 95 °C/20 s, 59 °C/30 s (TR) or 56 °C/30 s (TERT), 72 °C/30 s; hold 72 °C/3 min; melt 50 to 99 °C by increasing by 1 °C every 5 s. Each reaction comprised 10 µl of FastStart SYBR Green Master (Roche), 8 µl of DMPC water, 0.5 µl of each primer, and 1 µl of template.

A mixed model approach was utilised (package lme4) for all qPCR-based data, with genotype/condition as fixed factor and biological replicate as random intercept. Emmeans was used for post-hoc analyses. BH correction was applied in all experiments (if not stated differently in a specific legend).

### RNA immunoprecipitation (RIP)

A native RIP procedure was carried out based on the published protocol with modifications (Mermaz et al. 2018). Starting plant material was reduced to 2 grams and plant extracts were precleaned for 30 min with ChromoTek Binding Control Agarose Beads prior to immunoprecipitation. The results are normalised to 18S and the unbound fraction of the negative control.

### Primers

Primers are listed in **Supplementary Table 1**.

## Results

### Proteomic analysis reveals conserved components of the dyskerin-associated machinery in *Arabidopsis thaliana*

Interestingly, the correlation-based clustering of gene expression in 10-fold upregulated genes revealed a tightly correlated cluster containing dyskerin and several of its potential interactors identified in our screen (**Figure 2A-B**). The cluster comprises 17 genes, including an 11-gene subcluster composed mainly of putative dyskerin complex components previously characterized in humans (**Figure 2B** in red; **Figure 2C**). Integration of the proteomic and co-expression data revealed a cluster containing dyskerin and the *A. thaliana* homologs of conserved H/ACA RNP components and assembly factors, including NOP10, NHP2, GAR1, and NAF1, as well as TCAB1, all of which were enriched at least tenfold in the dyskerin-EYFP pull-down. In plants, GAR1 is represented by two paralogues, GAR1-1 and GAR1-2. Developmental expression data indicate that GAR1-2 is expressed predominantly in pollen (Ruprecht et al. 2017), which may explain its weak co-expression in **Figure 2D**. Thus, in addition to dyskerin, NOP10, NHP2 and TCAB1, which were identified in the NHP2-GFP dataset of Herridge et al. (2025), the dyskerin-EYFP dataset also contained NAF1 and GAR1.

**Figure 1.**
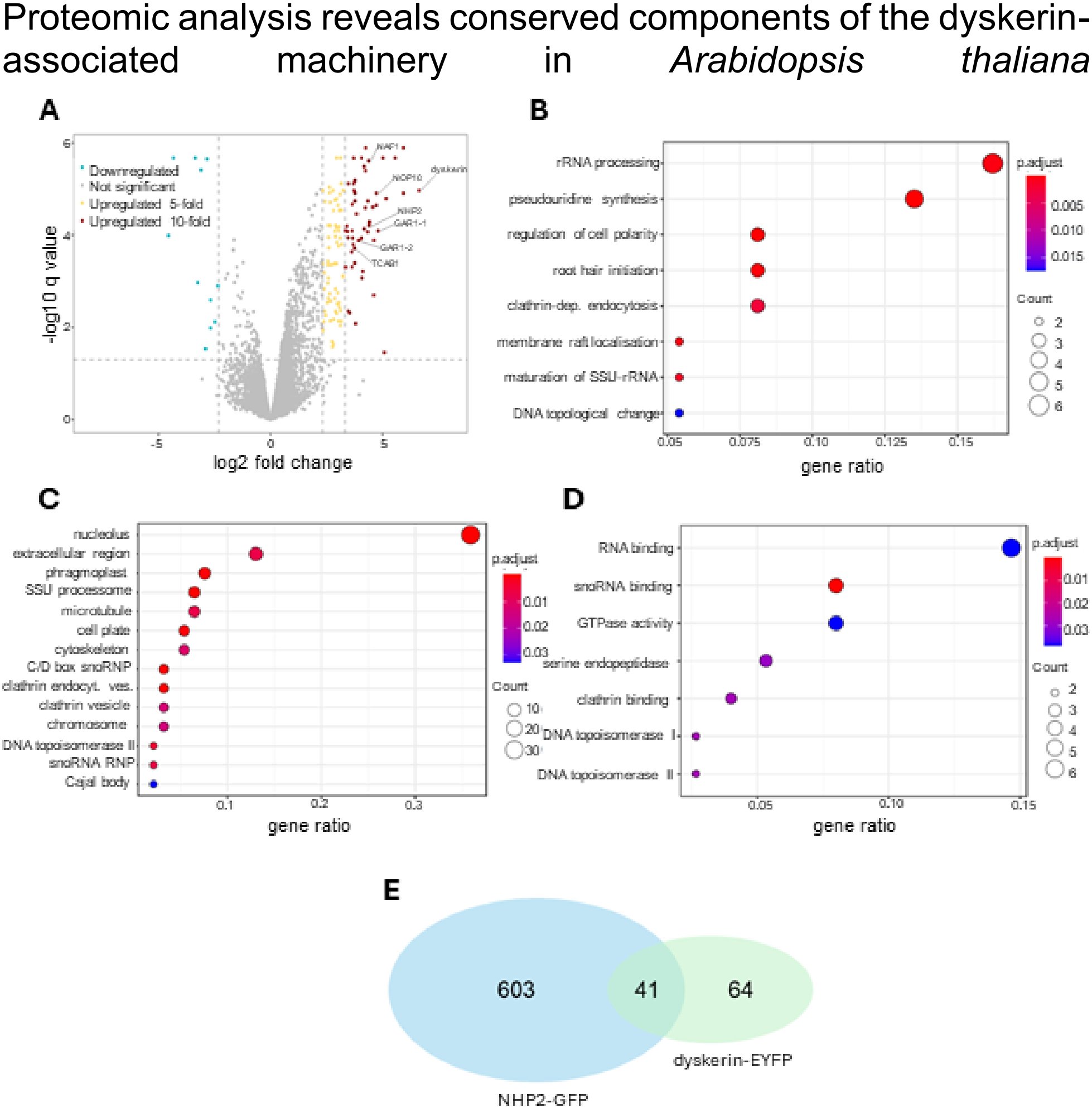
Proteomic analysis reveals conserved components of the dyskerin machinery in *A. thaliana* and additional associated proteins. **A)** Volcano plot representation of proteins co-purified with dyskerin-EYFP and identified by LC-MS/MS, compared to a GFP-containing control plant line (n=4). The distribution is based on log_2_ fold changes and q-values, with highlighted 5-fold (yellow) and 10-fold (red) enriched proteins. **B)** Gene Ontology (GO) Biological processes of at least 10-fold enriched proteins. **C)** GO Cellular components of at least 5-fold enriched proteins. **D)** GO Molecular function of at least 5-fold enriched proteins. **E)** Overlap of at least 5-fold enriched proteins in NHP2-GFP (Herridge et al. 2025) and dyskerin-EYFP (this publication) screens. The p-values in all GO graphs are calculated by the Fisher exact test and corrected for multiple testing using the Benjamini-Hochberg correction method.

**Figure 2.**
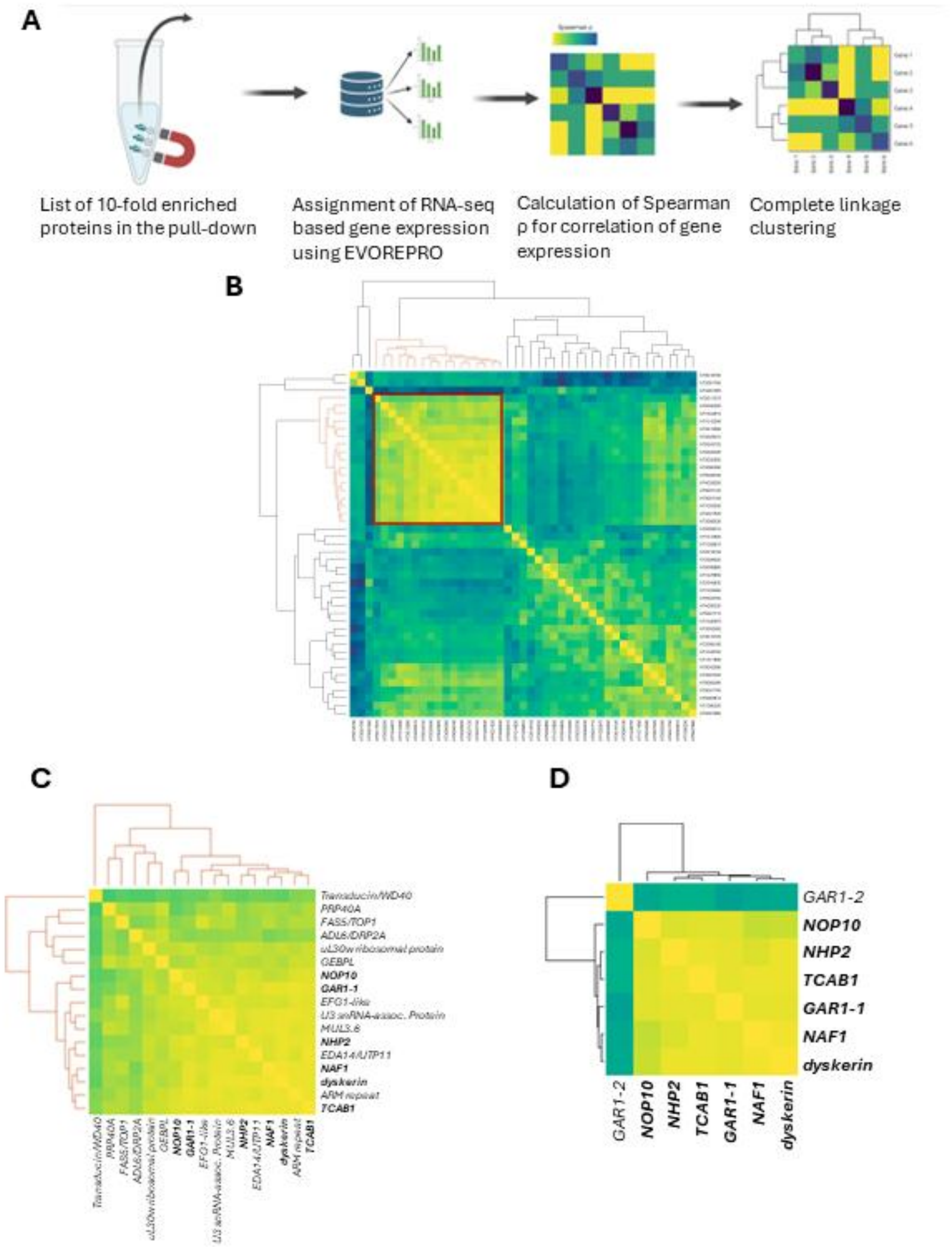
A co-expression heatmap of proteins enriched at least 10-fold in dyskerin-EYFP pull-downs. **A)** Schematic representation of the analysis pipeline. Gene expression data were obtained from the EvoRepro tool (Ruprecht et al. 2017). Spearman’s correlation coefficient (ρ) was calculated, and Euclidean distance complete linkage clustering was performed. **B)** Complete heatmap for all 10-fold enriched proteins with highlighted dyskerin-involving cluster in red. **C)** Subcluster involving dyskerin with AGI mapped to common names and highlighted putative dyskerin complex components. **D)** Heatmap of putative dyskerin complex components involving GAR1-2, outlying GAR1-homologue. The red part in **B** and **C** points to the same subcluster. Additional correlation data are presented in **Supplementary Figures 1 and Supplementary Figures 2**. A detailed list of proteins included in the heatmap is provided in **Supplementary Table 3**.

Plant dyskerin interactors remain poorly characterized, and current knowledge of dyskerin-associated biological processes in plants is largely inferred from studies in other organisms. To characterize the plant dyskerin interactome, we performed a high-throughput interactor screen using GFP-Trap beads pull-down of dyskerin-EYFP (**Supplementary Table 2**). Over 8000 proteins were identified, of which 105 were enriched at least fivefold (fold change (FC) ≥ 5). From this group, 45 proteins with FC ≥ 10 indicated potentially most strong/abundant interactions (**Figure 1A**). Gene Ontology (GO) analysis of proteins enriched at least tenfold revealed a significant representation of biological processes associated with rRNA processing and pseudouridine synthesis (**Figure 1B**), consistent with the established functions of dyskerin. Cellular component analysis identified the nucleolus as the predominant compartment associated with proteins enriched at least fivefold (**Figure 1C**), whereas RNA and snoRNA binding were among the most prominently represented molecular functions (**Figure 1D**). This is in concordance with a function of the dyskerin complex guided by snoRNAs and possibly also with telomerase complex organisation around the TR scaffold.

Comparison of the dyskerin-EYFP pull-down with the NHP2-GFP pull-down (Herridge et al. 2025) revealed an overlap of 41 proteins among those enriched at least fivefold (**Figure 1E**). This overlap indicates partial similarity between the proteins identified using the NHP2- or dyskerin-centred approaches, while each fusion also yielded a distinct set of identified proteins.

Together, the proteomic and co-expression analyses support the conservation of the core H/ACA RNP machinery in *A. thaliana* and identify additional dyskerin-associated proteins implicated in nucleolar function and RNA metabolism.

### The dyskerin interactome includes nucleolar and box C/D snoRNP-associated proteins

Our GO analysis revealed that a higher proportion of detected putative dyskerin interactors are localised to the nucleolus, as shown in **Figure 1C**. Interestingly, rather rare cellular compartments occur as well, like Cajal bodies, as they serve as a hub for the assembly of both H/ACA and C/D snoRNPs (Massenet 2016, Meier 2017), and they are also the site where human TR accumulates (Jády, 2004).

The presence of TCAB1, a Cajal-body-linked and well-described component of the human telomerase complex, but so far not well-characterised in plants, draws attention to other possibly telomerase-related interactors. In addition to conserved H/ACA RNP components and assembly factors (NOP10, NHP2, GAR1, NAF1), the dyskerin-EYFP pull-down identified several proteins previously implicated in nucleolar function or telomere maintenance, including nucleolin 1 (NUC1), nucleolin 2 (NUC2), and coilin (COIL).

Contrary to *NUC1* and *NUC2* expression differences, in the dyskerin-EYFP screen, NUC2 was twice more enriched compared to NUC1, absence of which was previously linked to telomere shortening (Pontvianne et al. 2016). Fibrillarin 2 (FIB2) was significantly enriched in the dyskerin-EYFP pull-down, whereas fibrillarin 1 (FIB1) was detected but did not show significant enrichment. Two additional box C/D snoRNP components, NOP56 and NOP58, were also enriched. In accordance, the intersection of screens performed by Herridge et al. (2025) shows shared interactomes of dyskerin and C/D box snoRNA RNPs (**Figure 1E**).

Several THO complex subunits 1, 2, 3, 4A-D, 5A-B, 6, and 7B were also identified in the dyskerin interactome, three of which were significantly enriched (FC >2). This finding is of particular interest because *A. thaliana* telomeres cluster around the nucleolus in a rosette-like arrangement. Given the previously reported association of THO complex components with mammalian telomeric chromatin and telomere homeostasis (Grolimund et al. 2013; Fernandes and Lingner 2023), these proteins represent additional candidates for investigating links between dyskerin-associated RNA metabolism and telomere maintenance.

Altogether, our analysis has shown that not only canonical dyskerin-associated proteins, but also TCAB1, NUC2, FIB1/2, coilin accessory proteins or THO complex subunits represent worthy candidates for research in the context of dyskerin and telomerase complex machineries.

### Mutations in GAR1-1, NAF1, and TCAB1 affect rosette development and photosynthetic performance

To investigate the contribution of dyskerin-associated factors to sporophyte development, we characterized seven mutant lines corresponding to the proteins identified in our proteomic analysis (**Figure 2**). Homozygous mutants of *dyskerin*, *nop10*, and *nhp2* could not be recovered, and these lines were maintained in the heterozygous state. The inability to recover homozygous *dyskerin* and *nop10* mutants has been reported previously (Kannan et al. 2008; Li et al. 2018) and our results extend this observation to *nhp2*. By contrast, homozygous plants were recovered for *gar1-1*, *gar1-2*, *naf1*, and *tcab1*. Among these, *naf1* and *tcab1* exhibited pronounced rosette phenotypes readily distinguishable from the wild type by visual inspection (**Figure 3A**).

**Figure 3.**
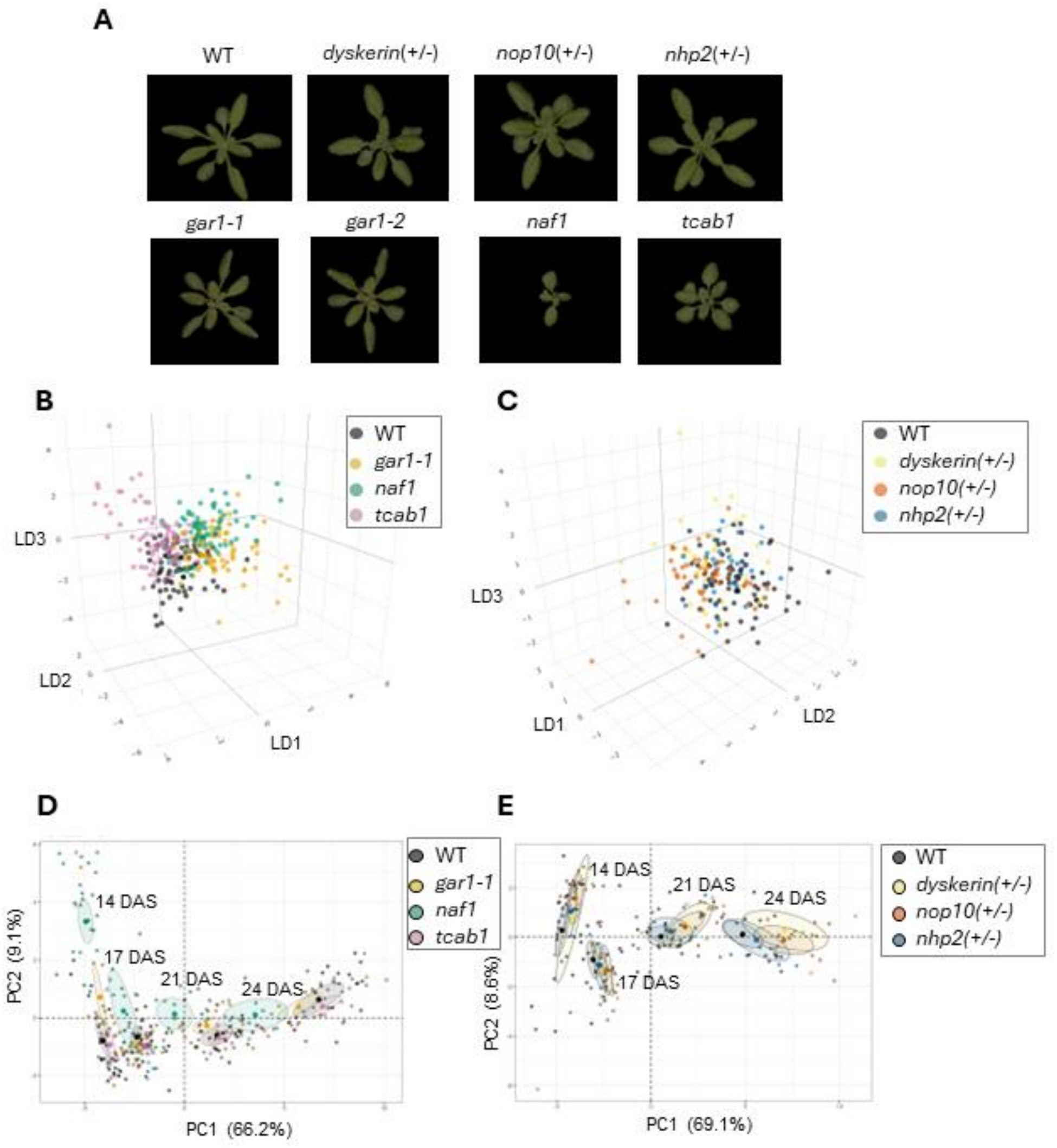
The rosette phenotyping shows quantitatively distinguishable phenotypes in homozygous, but not heterozygous, mutant lines. **A)** Representative images of homozygous (*naf1*, *tcab1*, *gar1-1,* and *gar1-2*) and heterozygous (*dyskerin(+/-)*, *nop10(+/-), and nhp2(+/-)*) mutant plants at the end phase of the experiment (24 Days after sowing (DAS)) show clear phenotype of *naf1 and tcab1*. More time points are displayed in **Supplementary** Figure 3. **B)** Linear discriminant analysis (LDA) for homozygous mutants (*gar1-1, naf1*, and *tcab1*) and WT shows possible separation of phenotypes (all data points). **C)** Linear discriminant analysis (LDA) for heterozygous mutants (*dyskerin(+/-)*, *nop10(+/-), and nhp2(+/-)*) and WT shows overlapping clusters indicating similarity of phenotypes. **D, E)** Principal component analysis (PCA) of 4 time points (14, 17, 21, 24 DAS) during the phenotyping experiment shows at least partial separability of homozygous phenotypes but not heterozygous ones. Centres of ellipses indicate the centroids. Ellipses represent confidence regions for the centroid estimates.

To characterize these phenotypes quantitatively, we monitored rosette development at four time points, from the emergence of the first true leaf till the onset of bolting in WT plants, recording 10 morphological parameters defined by Pavicic et al. (2017), 10 colour-related parameters (Awlia et al. 2016), and 5 chlorophyll fluorescence parameters. Linear discriminant analysis (LDA) distinguished the homozygous *gar1-1*, *naf1*, and *tcab1* mutants from WT, whereas the heterozygous *dyskerin*, *nop10*, and *nhp2* mutants showed considerable overlap with WT plants (**Figure 3B** and **3C**). Principal component analysis (PCA) revealed a similar pattern, with developmental progression accounting for the major source of phenotypic variation (**Figure 3D, 3E**). As the PCA highlights the main sources of variability in the dataset, it is clear that the growth-related changes are the most visible in the depiction, as time points do not form overlapping clusters. In both subsets of the experiment, the 4-time series formed clusters where *gar1-1, naf1*, and *tcab1* can be separated from WT in several time-points but *dyskerin(+/-)*, *nop10(+/-), and nhp2(+/-)* cannot. The growth of the representative plants is shown in **Supplementary Figure 3,** fitting the numeric trends presented in **Figure 3**.

To identify the phenotypic traits contributing most strongly to genotype discrimination, we applied a random forest (RF) classifier as a complementary machine learning approach to the *gar1-1*, *naf1*, and *tcab1* datasets **(Figure 4A-C)**. Model performance was evaluated using independent test subsets **(Supplementary Table 4)**, and variable importance was estimated from the mean decrease in classification accuracy and the Gini impurity measure (Greenwell and Boehmke 2020). Models trained on randomized datasets served as controls (**Supplementary Figure 4)**.

**Figure 4.**
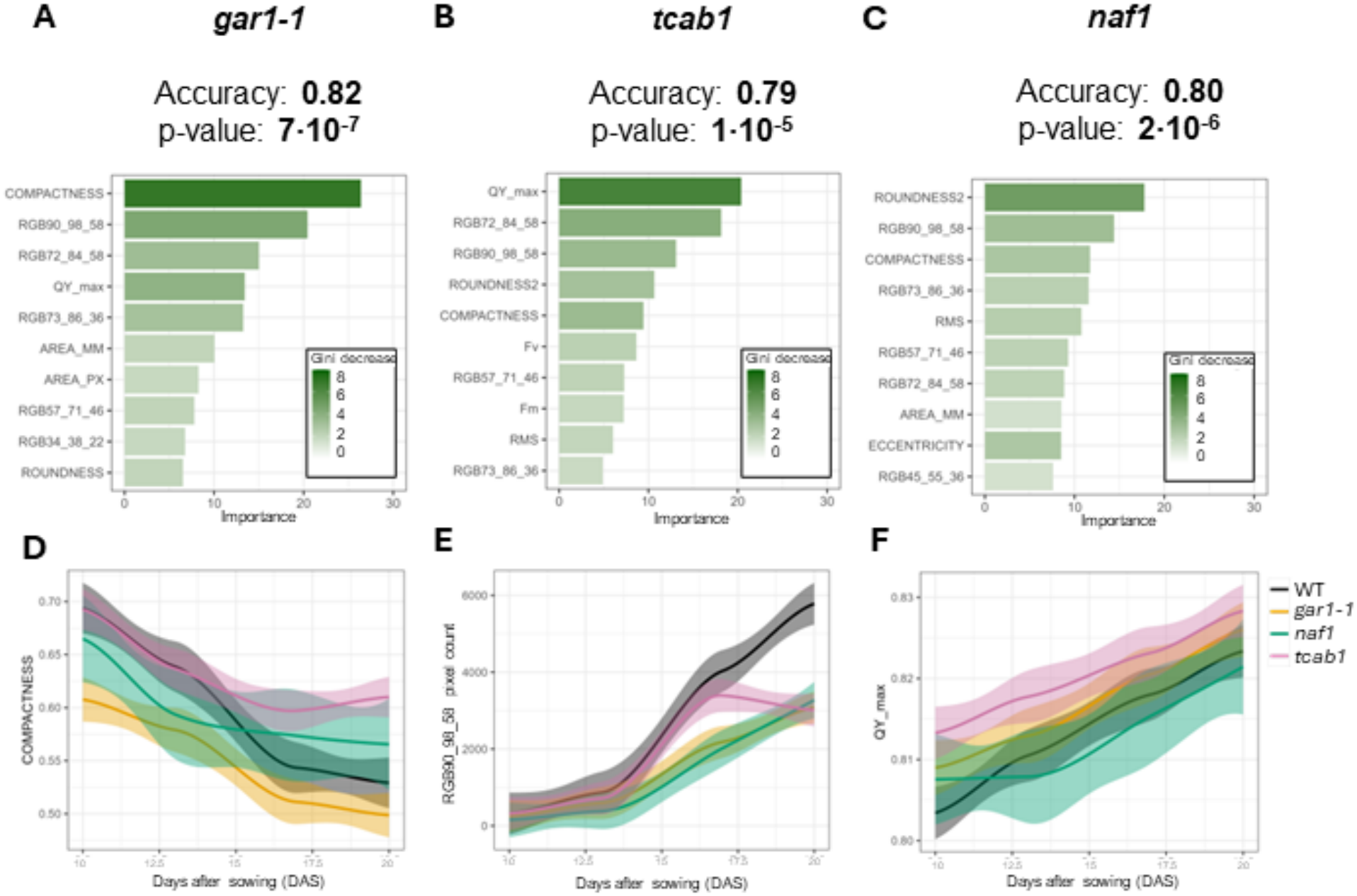
The random forest (RF) approach has accurately selected important parameters that distinguish the mutant genotypes (*gar1-1*, *naf1* and *tcab1*) from the WT. A-C. Importance calculated from the Accuracy of RF on the test dataset to distinguish between WT and mutant and the most important parameters estimated by mean decrease in Accuracy and mean decrease in Gini. **D-F** LOESS regression models for the selected parameters, leaf rosette “Compactness”, number of pixels of dark green colour “RGB90_98_58”, and maximum quantum yield (“QY_max”) show time-specific differences between mutants and WT. Confidence bands of LOESS regression are shown in shaded colours.

Using RF leaf rosette “Compactness” has been selected as an important parameter for genotype separation of the mutant lines *gar1-1, naf1*, and *tcab1*, where changes in rosette architecture were already observed **(Figure 4D).** In detail, *tcab1* rosettes became significantly more compact than WT at the end of the experiment, whereas *gar1-1* rosettes remained less compact throughout the whole experiment. Also, *naf1* shows a similar pattern, likely due to developmental defects, like delayed growth and altered leaf arrangement. The delayed growth is also apparent at the root level (**Supplementary Figure 5**).

All three mutant lines, *gar1-1, naf1*, and *tcab1,* exhibit altered leaf coloration (discoloration), while measuring the green colour in RGB color profiles. Not only the change in colour, mainly “RGB90_98_58” or “RGB72_86_56” in all three mutants, was selected by RF as a variable within the top three of highest importance score for the distinction, but also an ID-adjusted mixed model confirmed that, at the end of the experiment, all three lines had a significantly lower number of dark green pixels (LOESS regression shown in **Figure 4E**). Moreover, *naf1* has lower RGB90_98_58 throughout the whole experiment. As the number of dark green pixels is highly connected to plant size and the lines exhibited differences in growth rate, we also calculated Generalized linear model (GLM) on the RGB/Area pixel ratio. In such a case, the *gar1-1 and tcab1* still remained significantly different at the experiment endpoint, showing that they are truly discoloured. The *naf1* mutant also exhibited lower relative values, although the difference was statistically significant only at the beginning of the experiment. This suggests that *naf1* is discoloured in the early stages of rosette development, whereas its later phenotype may primarily reflect a reduced growth rate. In contrast, the phenotypes of *gar1-1* and *tcab1* cannot be explained by slower growth.

In addition to discoloration, also the maximum quantum yield (“QY_max”) of photosystem II (PSII) has been selected by the RF model as an important parameter for genotype separation for distinguishing *gar1-1* and especially *tcab1*. Measuring the maximum quantum yield of PSII in *A. thaliana* mutants provides a rapid, non-invasive readout of PSII photochemical efficiency and photoinhibition, and provides valuable information about photosynthetic performance (Roháček and Barták 1999; Motohashi et al. 2003; Satou et al. 2014). Mutant plants *gar1-1 and tcab1* exhibited slightly higher QY_max values than the control, suggesting increased maximum quantum efficiency of PSII, with the effect being more pronounced in *tcab1.* This trend is also apparent in the LOESS regression models in **Figure 4F**. Although discoloration and photosynthetic performance are not directly correlated, they might have a common denominator in leaf physiology.

Together, quantitative phenotyping revealed distinct alterations in rosette morphology, leaf coloration, and maximum PSII quantum yield in the homozygous *gar1-1*, *naf1*, and *tcab1* mutants. By contrast, no major differences in the measured rosette traits were detected between the heterozygous *dyskerin(+/-)*, *nop10(+/-)*, and *nhp2(+/-)* mutants and WT plants under the conditions examined.

### TCAB1 and NAF1 differentially affect telomerase activity and telomere homeostasis

Although dyskerin has previously been identified as a TR-associated protein in plants (Fajkus et al. 2019; Song et al. 2021), the contributions of its associated factors to plant telomerase function remain poorly understood. We therefore examined telomere length, the abundance of TR and TERT transcripts, and telomerase activity in the corresponding mutant lines.

Terminal restriction fragment (TRF) analysis revealed that telomeres in *tcab1* mutants were approximately 1 kb longer than those in WT plants, whereas no significant differences in telomere length were detected in the remaining mutant lines: *dyskerin*(+/-), *nop10*(+/-), *nhp2*(+/-), *gar1-1*, *gar1-2*, and *naf1* (**Figure 5A, Supplementary Figure 6**).

**Figure 5.**
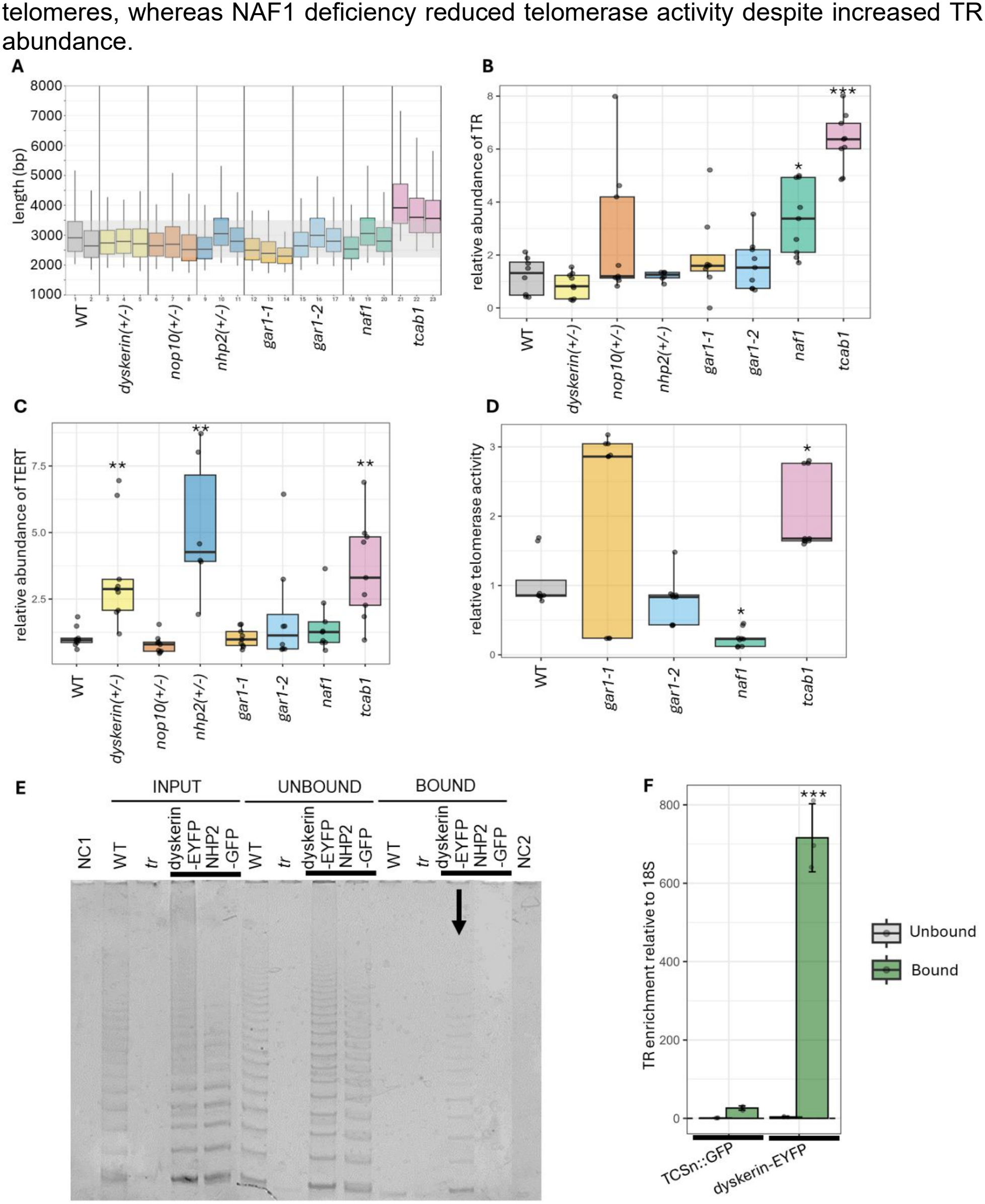
Impact of *dyskerin*(+/-), *nop10*(+/-), *nhp2*(+/-), *gar1-1*, *gar1-2*, *naf1*, and *tcab1* mutations on telomeres and telomerase. **A)** Terminal restriction fragments (TRF) analysis in WT and all mutant plants shows that telomeres are significantly elongated in the *tcab1* mutant line, but not in the other mutant lines, when three independent mutant plants were analysed. Raw TRF hybridisation image, analysed with the WALTER toolset (Lyčka et al. 2021), is displayed in **Supplementary** Figure 6. **B)** Relative abundance of telomerase RNA (TR) in the above-mentioned lines, measured by RT-PCR, shows higher relative TR abundance in *naf1* and *tcab1*. **C)** Relative abundance of mRNA, telomerase reverse transcriptase (TERT), in the above-mentioned lines reveals that *dyskerin(+/-)*, *nhp2(+/-)* and *tcab1* exhibit higher relative abundance. **D)** Telomerase activity of homozygous mutants (*gar1-1, gar1-2*, *naf1, tcab1*) quantified with the qTRAP (quantitative Telomere Repeat Amplification Protocol) method shows that *tcab1* mutants show higher telomerase activity. Conventional TRAP assay of all mutant lines is displayed in **Supplementary** Figure 7. Mixed factor GLM with a normal distribution was used for statistical testing, with experimental replicate as random intercept, emmeans post-hoc, BH correction, *<0.05, **<0.01, ***<0.001. **E)** The telomerase activity of UNBOUND, BOUND and INPUT fractions in pull-down with GFP-Trap beads was assessed by TRAP assay. Pull-down was performed with dyskerin-EYFP and NHP2-GFP; NC1, 2 (no telomerase extracts), WT and *tr* served as negative controls. **F)** The TR was strongly enriched in the dyskerin-EYFP pull-down compared to the TCSn::GFP negative control. TR enrichment was normalised to 18S rRNA abundance in each sample and relative to the unbound fraction of the negative control. Tukey boxplots show median, Q1-Q3 box, range whiskers and outliers as separate points.

To determine whether mutations in dyskerin-associated factors affect the abundance of the core telomerase components, we quantified TR and TERT transcripts by RT-qPCR (**Figure 5B and 5C**). TR abundance was significantly increased in *naf1* and *tcab1*, whereas no significant changes were detected in the remaining mutant lines. TERT transcript abundance was significantly increased in heterozygous *dyskerin(+/-)* and *nhp2(+/-)* mutants and in homozygous *tcab1* mutants.

The telomerase activities measured using the Telomere Repeat Amplification Protocol (TRAP) assay remained comparable to those of WT across all tested lines, although *naf1* showed a slight trend toward reduced activity (**Supplementary Figure 7**). To assess telomerase activity more precisely, we subsequently performed quantitative TRAP (qTRAP) analysis in the homozygous *tcab1*, *naf1*, *gar1-1* and *gar1-2* mutants. This analysis confirmed a statistically significant reduction of telomerase activity also in *naf1* and revealed increased activity in *tcab1* (**Figure 5D**).

Because TERT was not detected in the the dyskerin-EYFP pull-down proteomic screen (**Figure 1**), possibly due to its low abundance (Zheng et al. 2020), we investigated whether enzymatically active telomerase co-purified with dyskerin. Extracts from plants expressing dyskerin-EYFP or NHP2-GFP were subjected to affinity purification using GFP-Trap beads, and telomerase activity in the resulting fractions was assessed by TRAP. Besides the standard negative controls lacking telomerase extract (NC1, 2) and WT plants, also mutant plants in the gene coding for the RNA subunit, *tr,* were used *as* a negative control. Telomerase activity was detected in the bound fraction from dyskerin-EYFP plants but not in the corresponding fractions from NHP2-GFP plants or negative controls (**Figure 5E**).

Consistent with these observations, native RNA immunoprecipitation (RIP) revealed strong enrichment of TR in the dyskerin-EYFP-bound fraction **(Figure 5F)** relative to the GFP control (TCSn::GFP) (Liu and Müller 2017). Together, these findings provide biochemical evidence for the association of dyskerin with TR and enzymatically active telomerase in *A. thaliana*.

Collectively, these results reveal distinct contributions of TCAB1 and NAF1 to plant telomerase homeostasis. In particular, TCAB1 deficiency was associated with increased abundance of both TR and TERT transcripts, increased telomerase activity, and longer telomeres, whereas NAF1 deficiency reduced telomerase activity despite increased TR abundance.

### Genes encoding dyskerin-associated factors are preferentially expressed in the female gametophyte and early pollen stages

The inability to recover homozygous *dyskerin*, *nop10*, and *nhp2* mutants (**Figure 3**) prompted us to investigate the expression of genes encoding dyskerin-associated factors during reproductive development. (Li et al. 2018). We therefore reanalysed publicly available transcriptomic datasets representing female gametophyte cell types and successive stages of male gametophyte development (Julca et al. 2021; Klodová et al. 2023; Song et al. 2020 (PRJNA490038; E-MTAB-9456)). From the Song et al. 2020 dataset, we analysed diploid central cell (CC), synergids (SC), and egg cells (EGG). From the Julca et al. 2021 dataset, we analysed egg cells and a developmental series of the male gametophyte comprising uninucleate microspores (UNM), bicellular pollen (BCP), tricellular pollen (TCP), and mature pollen grain (MPG). Egg-cell data from both datasets were included to assess reproducibility across experiments. Multidimensional scaling (MDS) of GO scores showed strong similarity between the egg-cell samples from the two independent datasets, supporting the consistency of the analysis across independent datasets. The early pollen stages, UNM and BCP, also clustered closely, whereas the late pollen stages, TCP and MPG, were distinct from the other samples (**Supplementary Figure 8**).

Transcripts encoding the core H/ACA RNP components, dyskerin, NOP10, NHP2 and GAR1-1, were detected in the CC, EGG, and early pollen developmental stages (UNM, BCP) (**Figure 6A, 6B**). GAR1-2 transcripts were predominantly detected during early pollen development (UNM, BCP), with the highest expression levels observed in the central cell. Transcript abundance of several dyskerin-associated factors decreased during pollen maturation (TCP, MPG), with the highest expression levels observed in the central cell (**Figure 6B)**. Several genes encoding other nucleolar and Cajal body-associated proteins, including fibrillarins (genes *FIB1, FIB2*), nucleolins (*NUC1*, *NUC2)*, and coilin, exhibited similar developmental expression patterns (**Figure 6C**).

**Figure 6.**
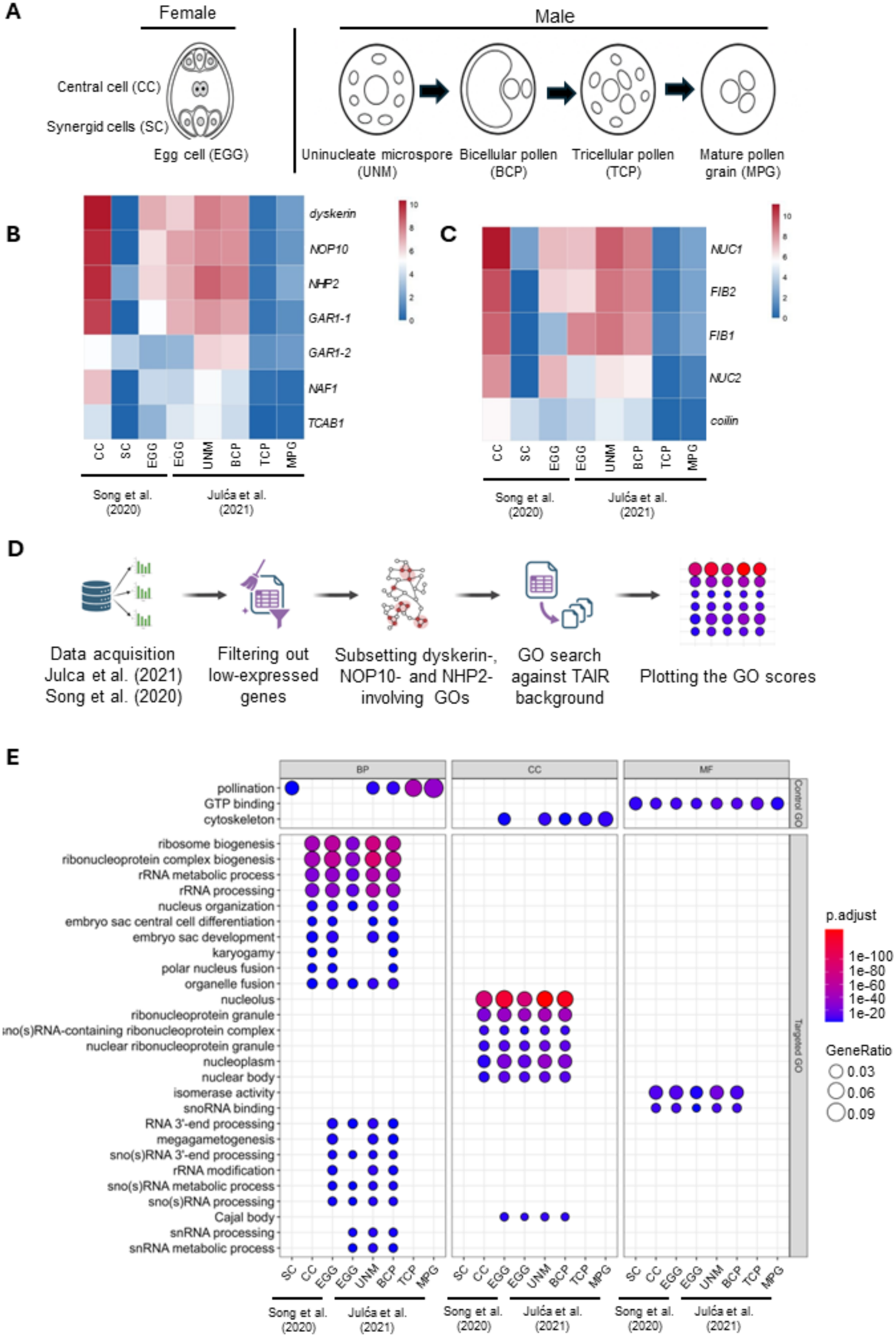
Genes encoding dyskerin-associated factors are preferentially expressed in the female gametophyte and early pollen stages. **A)** Schematic picture of developmental stages of pollen and ovule cells used for the data mining. **B)** Transcripts encoding dyskerin-associated factors accumulate predominantly in the central cell, egg cell, and early pollen stages, and show lower abundance in synergids and late pollen stages (TCP, MPG). and female SC. Heatmap of log_2_(n+1) transformed normalised counts. **C)** Transcripts encoding fibrillarins and nucleolar/Cajal NUC1, NUC2, and coilin are abundant in the female gametophyte (CC, EGG) and early but not late pollen stages nor female SC. Heatmap of log_2_(n+1) transformed normalised counts. The abbreviations are the following: uninucleate microspores (UNM), bicellular pollen (BCP), tricellular pollen (TCP), and mature pollen grain (MPG), synergid cells (SC), central cell (CC), egg cell (EGG). **D)** Schematic diagram of dyskerin-targeted GO term search. **E)** Three general ontologies (pollination (BP), GTP binding (MF) and cytoskeleton (CC)) were chosen as positive controls. GO for highlighting ontological categories containing dyskerin, NHP2, and NOP10 shows distinct processes in early and late pollen stages. Benjamini-Hochberg p-value adjustment.

To further characterize the developmental distribution of dyskerin-associated processes, we performed a targeted GO analysis focusing on categories containing *dyskerin*, *NHP2*, and *NOP10*. For each sample, we included only genes highly transcribed in certain tissues (accounting for 90% of the cumulative TPM (Nevosád et al. 2025)), thereby prioritising the major contributors to the transcriptome while reducing background noise (**Figure 6D**). To validate this selection strategy, we examined three GO terms expected to be represented in female (CC, SC, EGG) and male (UNM, BCP, TCP, MPG) reproductive datasets in the main GO categories: pollination in Biological Process (BP), generic GTP binding in all stages in Molecular Function (MF) and cytoskeleton-based localisation in Cellular Component (CC) (**Figure 6E**). Their expected distribution confirmed that the selected gene set retained major contributors to reproductive and fertilisation-related processes. Subsequently, the analysis of dyskerin-associated GO terms revealed the greatest similarity among the CC, EGG, and early pollen stages, namely UNM and BCP. These samples showed strong representation of terms related to rRNA processing and, particularly, snoRNA-associated processes. By contrast, these functional signatures were weak or undetectable in late pollen stages (TCP, MPG) and in synergid cells. Thus, dyskerin-associated RNA-processing machinery appears to be predominantly represented in the CC, EGG, and early stages of pollen development.

Collectively, these expression profiles indicate coordinated developmental regulation of genes encoding dyskerin-associated factors and suggest a prominent role for H/ACA RNP-associated processes during female gametophyte development, particularly in the central cell, and during early pollen development.

### NHP2 is required for normal female gametophyte development and reproductive success

As previously reported for *dyskerin* and *nop10* (Kannan et al. 2008, Li et al. 2018), homozygous *nhp2* mutants could not be recovered, suggesting an essential role for NHP2 during reproductive or subsequent developmental stages. To distinguish between defects in gametophyte function or mutant-allele transmission and homozygous lethality during sporophytic development, we characterized three independent heterozygous *NHP2* mutant lines *nhp2-1(+/-), nhp2-2(+/-),* and *nhp2-3(+/-)*. The positions of the mutations within the *NHP2* gene and the primers used for genotyping are shown in **Supplementary Figure 9.**

All three mutant lines exhibited germination rates comparable to WT with no significant increase in the proportion of non-germinating seeds, after 5 days of germination (**Supplementary Figure 10A**). However, segregation analysis using BASTA or antibiotic resistance selection revealed a significant deviation from the expected Mendelian 3:1 resistant-to-sensitive ratio among the progeny of heterozygous plants carrying a dominant resistance marker. Whereas 75% of the progeny were expected to be resistant, only approximately 50% of the progeny of *nhp2-2(+/−)* and *nhp2-3(+/−)* exhibited resistance (**Supplementary Figure 10B**). These findings suggest impaired transmission of the mutant alleles and indicate that the failure to recover homozygous mutants may result from defects occurring before seed maturation rather than during germination.

Despite reduced seed set per silique, all three *nhp2* mutant lines produced a greater total seed mass per plant than WT (**Figure 7A-C**), Mutant siliques contained fewer normally developing seeds and more abnormal or aborted reproductive structures. The observed ratio of normally developing to abnormal seeds differed significantly from both 3:1 (p-value < 2.2*10^-16^) and 1:1 (4.0*10^-15^) expected Mendelian ratios.

**Figure 7:**
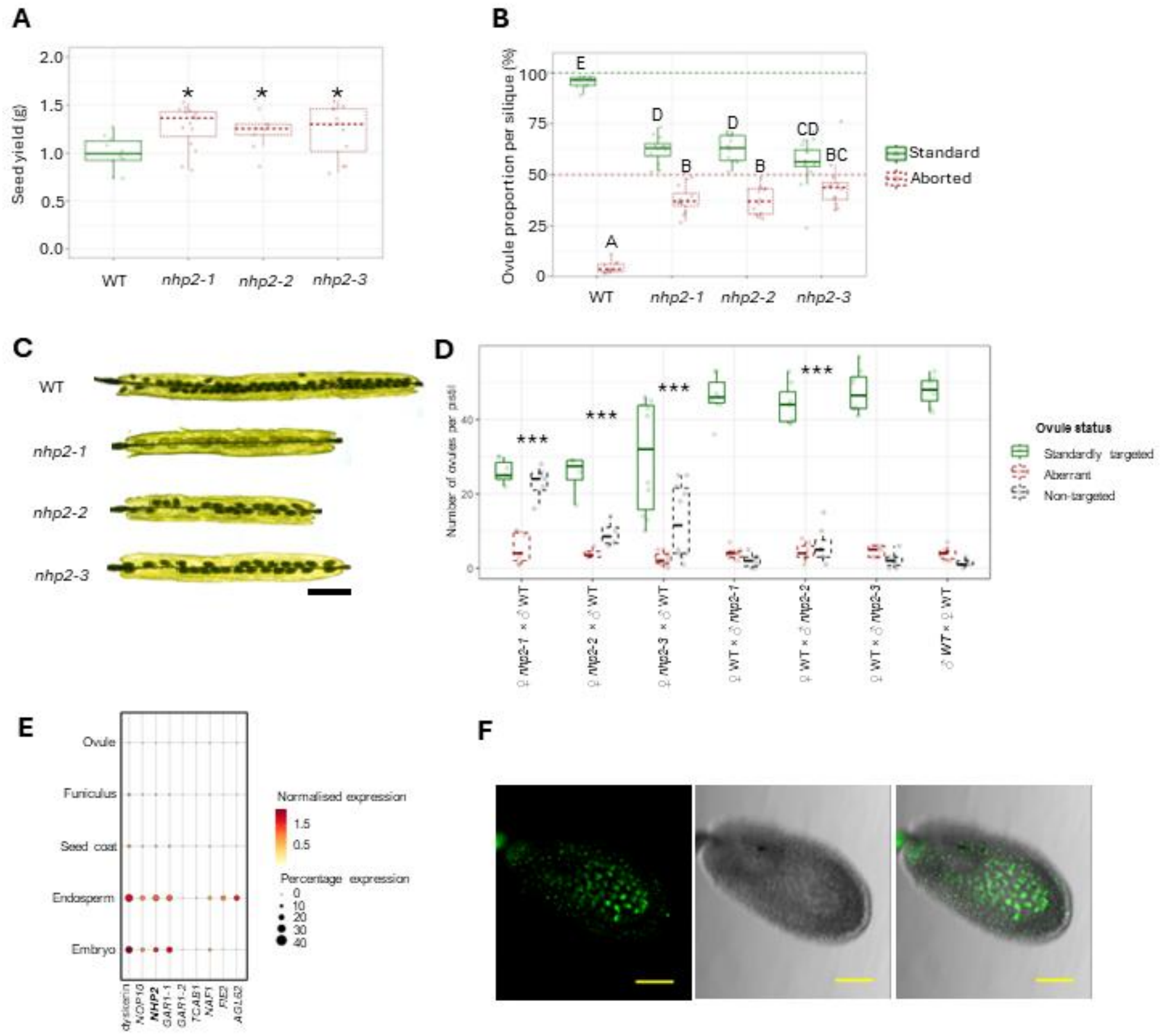
NHP2 is required for normal female gametophyte development and reproductive success. **A)** Seed yield of *nhp2(+/-)* alleles is slightly elevated in relative comparison to WT (Kruskal-Wallis; Dunn post-hoc; BH correction; * p-value < 0.05 compared to WT). **B)** Seed setting of *nhp2(+/-)* alleles, counting normally developing and abnormalities per silique (Poisson-based GLM; emmeans; BH correction; CLD p-value < 0.05). All three *nhp2(+/-)* alleles have an elevated number of abnormalities per silique. **C)** Representative images of siliques connected to **B**. **D)** Pistil-wise counts of fertilisation success based on aniline blue staining of manually fertilised pistils in *nhp2(+/-)* alleles and WT. In general, a higher number of untargeted ovules occurs if any of the *nhp2(+/-)* alleles serve as female (negative binomial GLM, emmeans post-hoc, BH correction, *<0.05, **<0.01, ***<0.001). **E)** Dyskerin complex components are expressed in 3-days-after-pollination embryo and endosperm (snRNA-seq; Martin et al., 2026; https://seedatlas.wi.mit.edu/). **F)** Confocal image of a proNHP2:NHP2-GFP bearing seed with a white field background shows post-fertilisation expression of *NHP2* in peripheral endosperm.

To determine the relative contributions of the male and female parents to the reproductive phenotype, we performed reciprocal crosses between WT and heterozygous *nhp2* mutants and examined pollen tube growth and ovule targeting by aniline blue staining (**Figure 7D, Supplementary Figure 10C**). The predominant abnormality was the occurrence of untargeted ovules containing internal callose deposits, consistent with embryo sac degeneration. Non-targeted ovules, polytubey ovules and pollen tube coiling were observed only rarely and were therefore combined into a single “aberrant” category for graphical presentations and statistics. When *nhp2(+/-)* plants were used as pollen donors (♂ *nhp2(+/-)*), only a small number of ovules remained untargeted or showed other abnormalities. By contrast, when *nhp2(+/-)* plants were used as the female parent (♀ *nhp2(+/-)*) and pollinated with WT pollen (♂ WT), we observed a significantly elevated number of untargeted ovules. The overall female-parent effect was highly significant (*p-value <* 10^-4^), indicating that the reproductive defects associated with *nhp2(+/-)* plants arise predominantly from impaired female gametophyte development or function before fertilisation, with substantially weaker effects associated with the male parent.

To investigate the expression of dyskerin-associated factors during early seed development, we analysed transcriptomic data from embryos and endosperm at 3 days after pollination (Martin et al. 2026) (**Figure 7E**). Transcripts encoding dyskerin, NOP10, NHP2, and GAR1-1 were detected in a substantial proportion of endosperm cells, comparable to that observed for the endosperm identity markers *FERTILIZATION-INDEPENDENT ENDOSPERM 2 (FIE2)* and *AGAMOUS-LIKE 62 (AGL62)* (Kang et al. 2008; Zhang et al. 2018).

Consistent with these transcriptomic data, NHP2-GFP fluorescence was detected in the developing endosperm of *proNHP2:NHP2-GFP* (**Figure 7F**, **Supplementary Figure 11**), indicating that NHP2 expression extends beyond gametophyte development into early seed development.

Together, our findings identify NHP2 as an important contributor to female gametophyte development and function before fertilisation, while its continued expression in the embryo, endosperm, and actively developing tissues suggests additional roles during post-fertilisation development and growth.

## Discussion

Despite the evolutionary conservation of the H/ACA RNP machinery, the functional contributions of individual dyskerin-associated factors to plant development and telomerase regulation remain poorly understood. Our findings reveal a conserved set of dyskerin-associated proteins in *Arabidopsis thaliana* but demonstrate distinct consequences of mutations affecting individual components. In particular, we identify contrasting contributions of TCAB1 and NAF1 to telomerase homeostasis and extend the previously established reproductive roles of dyskerin and NOP10 to NHP2. These findings highlight the functional diversification of dyskerin-associated factors and suggest that their developmental roles extend beyond their contributions to telomere maintenance.

### Conservation and functional diversity of the plant dyskerin interactome

The dyskerin-EYFP affinity purification–mass spectrometry analysis provides an experimental framework for characterizing dyskerin-associated proteins in plants. The enrichment of proteins involved in rRNA processing, pseudouridine synthesis, and nucleolar functions is consistent with the established role of dyskerin in H/ACA RNP-mediated RNA modification. The identification of NOP10, NHP2, GAR1, and NAF1 among the most highly enriched proteins supports the evolutionary conservation of H/ACA RNP composition and biogenesis in plants. The additional enrichment of TCAB1 suggests conservation of at least some molecular associations previously characterized in mammals.

Comparison with the NHP2-GFP interactome highlights both shared and divergent interaction profiles. The overlap of 41 proteins enriched at least fivefold in both the dyskerin-EYFP and NHP2-GFP datasets indicates substantial, although incomplete, overlap between their associated protein networks. Differences between the two datasets may reflect component-specific molecular associations, differences in expression or subcellular distribution, or technical aspects of affinity purification.

Beyond the canonical H/ACA RNP machinery, the enrichment of nucleolins, coilin, FIB2, and other box C/D snoRNP-associated proteins, including NOP56 and NOP58, suggests a close association between distinct RNA-processing and modification machineries within the nucleolus and Cajal bodies. These associations may reflect shared RNA substrates, common sites of RNP assembly, or the spatial proximity of nucleolar RNA-processing pathways rather than stable interactions between individual RNP complexes. The detection of THO complex subunits is also of interest given their previously reported association with telomeric chromatin and telomere maintenance (Grolimund et al. 2013; Fernandes and Lingner 2023). Whether these associations reflect functional links between dyskerin-mediated RNA metabolism and chromosome-end maintenance remains to be determined.

Together, the proteomic data support the conservation of the H/ACA RNP machinery in plants while identifying additional molecular associations potentially linking dyskerin to nucleolar RNA metabolism, RNP biogenesis, and telomere-related processes. These findings provide a basis for investigating whether conserved dyskerin-associated factors have retained or acquired distinct functions in plants.

### Dyskerin-associated factors contribute to vegetative development and photosynthesis-related traits

The distinct rosette phenotypes of the homozygous *gar1-1*, *naf1*, and *tcab1* mutants suggest that individual dyskerin-associated factors contribute differently to vegetative development. Whereas *naf1* exhibited pronounced developmental delay, the phenotypes of *gar1-1* were more subtle and became apparent primarily through quantitative phenotyping. By contrast, no major alterations in rosette development were detected in heterozygous *dyskerin(+/-)*, *nop10(+/-)*, and *nhp2(+/-)* mutants, suggesting that one functional allele is sufficient to support vegetative development under the conditions examined. However, differences in gene dosage and residual protein activity among the analysed mutant lines preclude direct comparisons of the relative importance of individual components for vegetative development.

The altered leaf coloration and PSII quantum yield observed in several mutant lines raise the possibility of a functional link between dyskerin-associated RNA metabolism and chloroplast function. RNA pseudouridylation has previously been implicated in chloroplast development, as illustrated by the role of the chloroplast-localized pseudouridine synthase SUPPRESSOR OF VARIEGATION1 (SVR1) in chloroplast RNA metabolism (Yu et al. 2008; Sun et al. 2019). However, unlike SVR1, the factors examined here are primarily associated with nuclear RNA metabolism. Their effects on chloroplast-related traits may therefore arise indirectly through altered rRNA processing, ribosome biogenesis, translation, or the expression of nuclear-encoded chloroplast proteins. Because pseudouridylation was not directly examined in the present study, the molecular basis of these phenotypes remains unresolved.

Together, these observations suggest that the developmental functions of dyskerin-associated factors extend beyond their established roles in telomerase regulation, although the molecular basis of their contributions to vegetative growth and photosynthesis-related traits remains to be established.

### Dyskerin-associated factors differentially affect telomerase homeostasis in *A. thaliana*

In addition to their canonical roles in H/ACA RNP biogenesis, dyskerin-associated proteins contribute to telomerase RNP assembly and stability in several eukaryotic systems. Therefore, we examined how mutations affecting dyskerin, NHP2, NOP10, GAR1, NAF1, and TCAB1 influence telomere lengths, telomerase activity, and the steady-state abundance of the core telomerase components, TR and TERT.

Among the dyskerin-associated factors examined here, TCAB1 exhibited the broadest telomerase-associated mutant phenotype. The coordinated increases in TR and TERT transcript abundance, extractable telomerase activity, and telomere length in *tcab1* suggest that TCAB1 contributes to restricting telomerase activity or telomere length in *A. thaliana*. In human cells, TCAB1 deficiency can also result in TR accumulation, although this is accompanied by altered intracellular trafficking and impaired telomerase assembly (Klump et al. 2023). Studies in human cancer cells have also reported that disruption of TCAB1 does not necessarily reduce extractable telomerase activity (Wang et al. 2023). Thus, despite some parallels between plants and mammals, the consequences of TCAB1 deficiency for TR abundance, its effects on telomerase function and telomere maintenance may differ between these organisms. In particular, telomere length reflects the cumulative balance between telomere extension and shortening during development and may not directly correspond to telomerase activity measured at a single developmental stage. The increased TR and TERT transcript abundance in *tcab1* may reflect compensatory responses to altered RNP assembly or intracellular trafficking, changes in RNA turnover, or a plant-specific regulatory function of TCAB1. Given the substantial structural differences between plant and mammalian telomerase RNAs, particularly the absence of the canonical H/ACA domain in *A. thaliana* TR (Fajkus et al. 2019), the molecular mechanisms underlying TCAB1-dependent telomerase regulation may not be fully conserved.

In contrast to *tcab1*, *naf1* mutants exhibited reduced telomerase activity despite increased TR abundance. In mammals, NAF1 contributes to H/ACA RNP assembly, and NAF1 haploinsufficiency results in reduced telomerase RNA abundance (Grozdanov et al. 2009; Stanley et al. 2016). The absence of a comparable reduction in TR abundance in *A. thaliana naf1* suggests that impaired telomerase activity may arise at a step downstream of RNA accumulation, potentially involving RNP maturation, assembly, or catalytic function. Thus, although both *tcab1* and *naf1* exhibit increased TR abundance, the contrasting effects on telomerase activity point to distinct contributions of these factors to telomerase homeostasis.

In humans, disease-associated variants affecting dyskerin, NHP2, and NOP10 frequently reduce TR abundance and lead to progressive telomere shortening (Vulliamy et al. 2008; Benyelles et al. 2020; Tang et al. 2020; Maliński et al. 2023). By contrast, neither reduced TR abundance nor telomere shortening was detected in the corresponding heterozygous *A. thaliana* mutants. Conventional TRAP assays also revealed no pronounced reduction in telomerase activity in these lines. One functional allele may therefore provide sufficient activity to maintain telomere homeostasis under the conditions examined. The increased TERT transcript abundance in heterozygous *dyskerin* and *nhp2* mutants may reflect compensatory regulation in response to impaired H/ACA RNP function, although the underlying mechanism remains unknown. Similarly, the absence of pronounced telomerase-associated phenotypes in the individual *gar1* mutants is consistent with the comparatively limited effects of GAR1 disruption on telomerase RNA accumulation reported in other organisms (Dez et al. 2001; Vulliamy et al. 2008). However, potential functional redundancy between the two GAR1 paralogs in *A. thaliana* cannot be excluded. These observations emphasize that the consequences of impaired H/ACA RNP function may depend on the affected component, allele strength, gene dosage, and organism-specific features of telomerase RNA biogenesis.

The co-purification of telomerase activity with dyskerin-EYFP and the enrichment of TR in native RNA immunoprecipitation experiments provide complementary biochemical evidence for the association of *A. thaliana* dyskerin with enzymatically active telomerase. A similar association was previously demonstrated in *Allium cepa* (Fajkus et al. 2019). Together with previous evidence that dyskerin recognizes the three-way junction of *A. thaliana* TR (Song et al. 2021) these findings support the evolutionary conservation of dyskerin association with telomerase despite substantial divergence in telomerase RNA structure. By contrast, telomerase activity was not reproducibly recovered with NHP2-GFP. This negative result should be interpreted cautiously because differences in protein abundance, accessibility of the GFP tag, interaction stability, or affinity purification efficiency may influence the recovery of active telomerase. Whether other canonical H/ACA RNP components associate stably or transiently with the active plant telomerase complex therefore remains an open question.

### Core H/ACA RNP components contribute to female gametophyte development and reproductive success

Previous studies have established important roles for dyskerin and NOP10 in *A. thaliana* reproduction (Kannan et al. 2008, Li et al. 2018), and our findings extend this reproductive requirement to NHP2.

The inability to recover homozygous *nhp2* mutants, together with distorted segregation and the increased frequency of untargeted ovules in reciprocal crosses involving heterozygous mutant female parents, indicates a predominant defect in female reproductive development. Internal callose deposition in untargeted ovules is consistent with embryo sac degeneration before fertilization. Although these observations strongly implicate impaired female gametophyte development or function, a contribution of surrounding maternal sporophytic tissues cannot be excluded.

The preferential impairment of female reproductive development may reflect differences in the requirement for H/ACA RNP function between male and female gametophytes. Consistent with this possibility, transcriptomic analyses revealed high expression of several core H/ACA RNP components in the central cell and egg cell, whereas their transcript abundance decreased during pollen maturation. Although these expression profiles do not establish differences in functional requirements, they suggest that H/ACA RNP-associated RNA-processing pathways may be particularly important at specific stages of gametophyte development.

The similar reproductive phenotypes associated with mutations affecting dyskerin, NOP10, and NHP2 are consistent with impairment of their shared functions in H/ACA RNP biogenesis and activity. Rapid nuclear divisions and the demand for ribosome biogenesis during female gametophyte development may render this developmental process particularly sensitive to perturbations in RNA modification and processing. The prominent expression of H/ACA RNP components in the central cell is consistent with this possibility. Nevertheless, whether the reproductive defects result from impaired pseudouridylation, altered rRNA processing, reduced ribosome biogenesis, or additional functions of individual components remains to be established.

Notably, the reproductive defects associated with heterozygous *dyskerin*, *nop10*, and *nhp2* mutations were not accompanied by detectable telomere shortening or pronounced reductions in bulk telomerase activity. Conversely, the substantial changes in telomerase homeostasis observed in *tcab1* were not associated with comparable reproductive defects. These observations suggest that the reproductive functions of core H/ACA RNP components may be at least partly separable from their roles in telomere maintenance and may instead reflect their broader contributions to RNA modification and processing. Nevertheless, tissue-specific alterations in telomerase function that are not detectable in whole-seedling extracts cannot be excluded.

Interestingly, reduced seed set per silique in the heterozygous *nhp2* mutants was accompanied by increased total seed mass per plant. This apparent paradox may reflect compensatory prolonged flowering under reduced fertility, as a pattern previously reported also in other mutants. Compensatory responses to reduced fertility have been linked to the regulation of inflorescence arrest by developing fruits and their contribution to auxin transport (Ware et al. 2020). Impaired seed set in *nhp2* mutants may therefore delay inflorescence arrest and prolong flowering, potentially accounting for the increased total seed mass. Whether such a compensatory mechanism operates in these mutants remains to be established.

The expression of core H/ACA RNP components in the developing embryo and endosperm suggests that their developmental functions may extend beyond gametophyte development. In particular, the detection of NHP2-GFP in developing endosperm is of interest in light of the proposed involvement of pseudouridylated RNAs in proper endosperm development and in the response to parental genome imbalance underlying the triploid block (Herridge et al. 2025), a reproductive barrier caused by abnormal parental genome ratios in the endosperm, leading to seed abortion. It further suggests that NHP2-dependent RNA-modification pathways may be required both during and after fertilisation. Interestingly, consistent with a broader association with actively dividing or rapidly developing tissues, NHP2-GFP was also detected in the root apical meristem, excluding the root cap, and from the early stages of lateral root initiation. This suggests a broader association of NHP2 with actively proliferating or differentiating tissues. These expression patterns, however, do not establish a functional requirement for NHP2 in these developmental processes.

Dissecting the postfertilization functions of core H/ACA RNP components is complicated by the severe reproductive defects associated with their disruption. Although partial complementation of dyskerin deficiency has provided access to otherwise inaccessible developmental stages (Herridge et al. 2025), accompanying developmental abnormalities complicate the interpretation of reproductive phenotypes. Stage- or tissue-specific complementation and conditional depletion approaches will therefore be particularly valuable for distinguishing gametophytic, embryonic, and endosperm-specific functions of the H/ACA RNP machinery.

Together, our findings support the evolutionary conservation of the dyskerin-associated machinery in plants while revealing distinct contributions of individual components to telomerase homeostasis and plant development. The contrasting phenotypes of *tcab1* and *naf1* highlight the complexity of plant telomerase regulation, whereas the requirement for NHP2 in female reproductive development extends the previously established reproductive functions of core H/ACA RNP components. The partial uncoupling of developmental and telomerase-associated phenotypes suggests that these conserved factors contribute to plant development through multiple molecular pathways. Elucidating their contributions to RNA modification, RNP assembly, and tissue-specific RNA metabolism will be essential for understanding how the dyskerin-associated machinery coordinates plant development and genome integrity.

## Author Contributions

P. P. S. designed the project with input from J. R. and A. R.; J. F. and P. P. S. acquired funding; J. D. provided the proNHP2:NHP2 line; J. R., A. R., A. Ku., A. Kr., K. M. and G. L. performed experiments; J. R., A. Ku., A. Kr., T. V. P., G. L. and Z. Z. analysed the data. A. R. and J. R. wrote the manuscript. All authors contributed to reviewing and editing of the manuscript.

## Supporting information

Primers

Dyskerin-EYFP pull-down protein list

Heatmap accessions

Performance (accuracies, balanced accuracies, significance, no information rate; NIR) of random forest models on testing subset

Key protein accessions

Phenotyping data

## Acknowledgment

CIISB, Instruct-CZ Centre of Instruct-ERIC EU consortium, funded by MEYS CR infrastructure project LM2023042 and European Regional Development Fund-Project „Innovation of Czech Infrastructure for Integrative Structural Biology“ (No. CZ.02.01.01/00/23_015/0008175), is gratefully acknowledged for the financial support of the measurements at the CEITEC Proteomics Core Facility. Computational resources were provided by the e-INFRA CZ project (ID:90254), supported by MEYS CR. Plant Sciences Core Facility of CEITEC Masaryk University is acknowledged for the technical support. We acknowledge the core facility CELLIM supported by the Czech-BioImaging large RI project (LM2023050 funded by MEYS CR) for their support with obtaining scientific data presented in this paper.

## Data availability statement

Acquired mass spectrometry data: https://doi.org/10.5281/zenodo.21872182.

## Supplementary Material

### Supplementary Figures

**Supplementary Figure 1:**
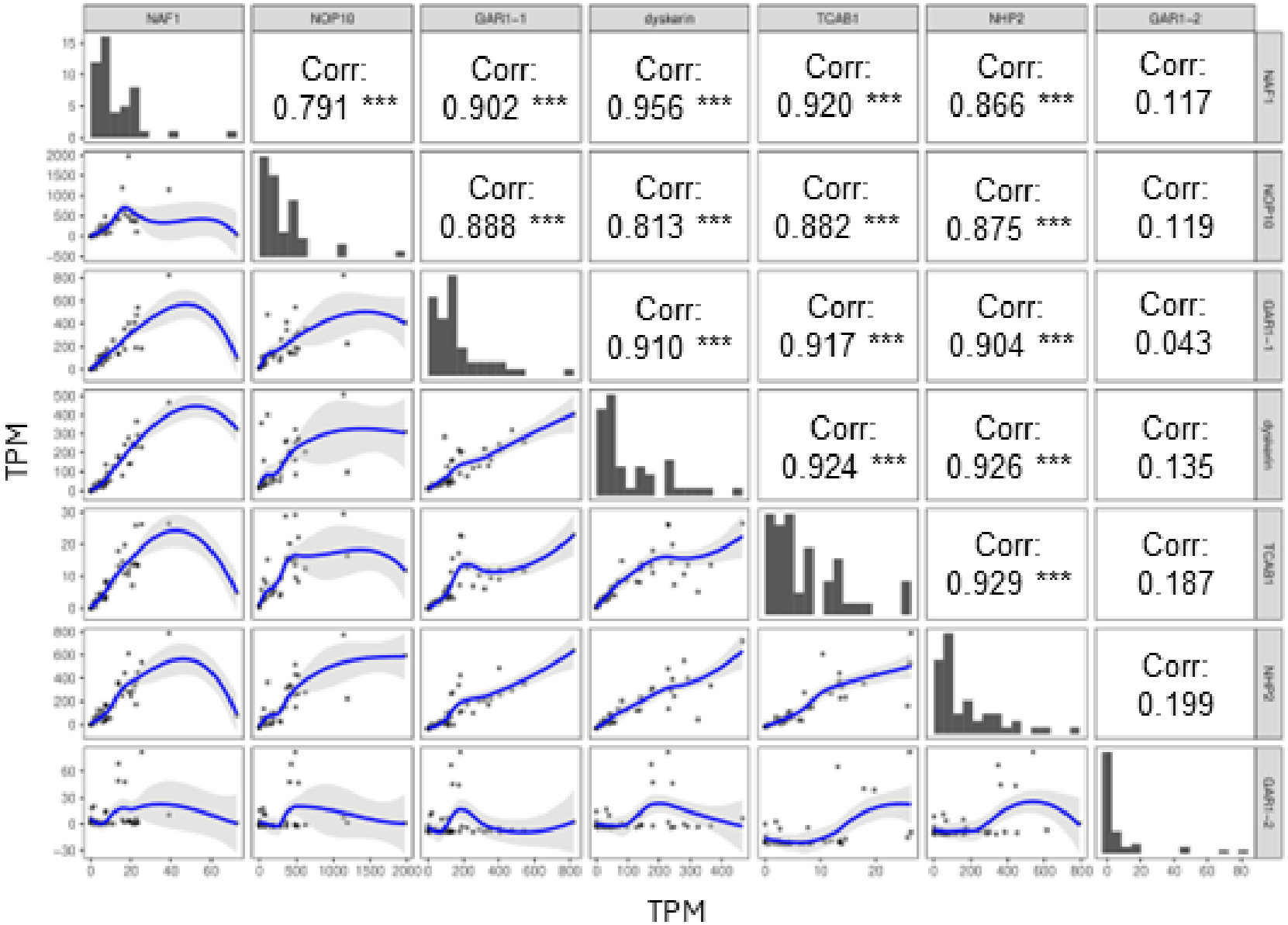
Correlation matrix showing correlations of gene expressions of putative dyskerin complex components. The diagonal shows histograms of expression profiles for each gene of interest. The blue line represents LOESS regression with a grey confidence band as a tool for estimation of correlation (nearly flat curve in the *GAR1-2* and other genes, e.g., *NAF1*, *NOP10*, *GAR1-1* row hints at absence of correlation, present in others) and estimation of linearity (likely nonlinear in the *NOP10* x *NHP2* column, likely linear in the case of, e.g., *dyskerin* x *NHP2*). Because of non-linearity, the correlation measure is the Spearman coefficient (−1 negative; 0 no; +1 positive correlation). Stars represent significance (*<0.05; **<0.01; ***<0.001).

**Supplementary Figure 2:**
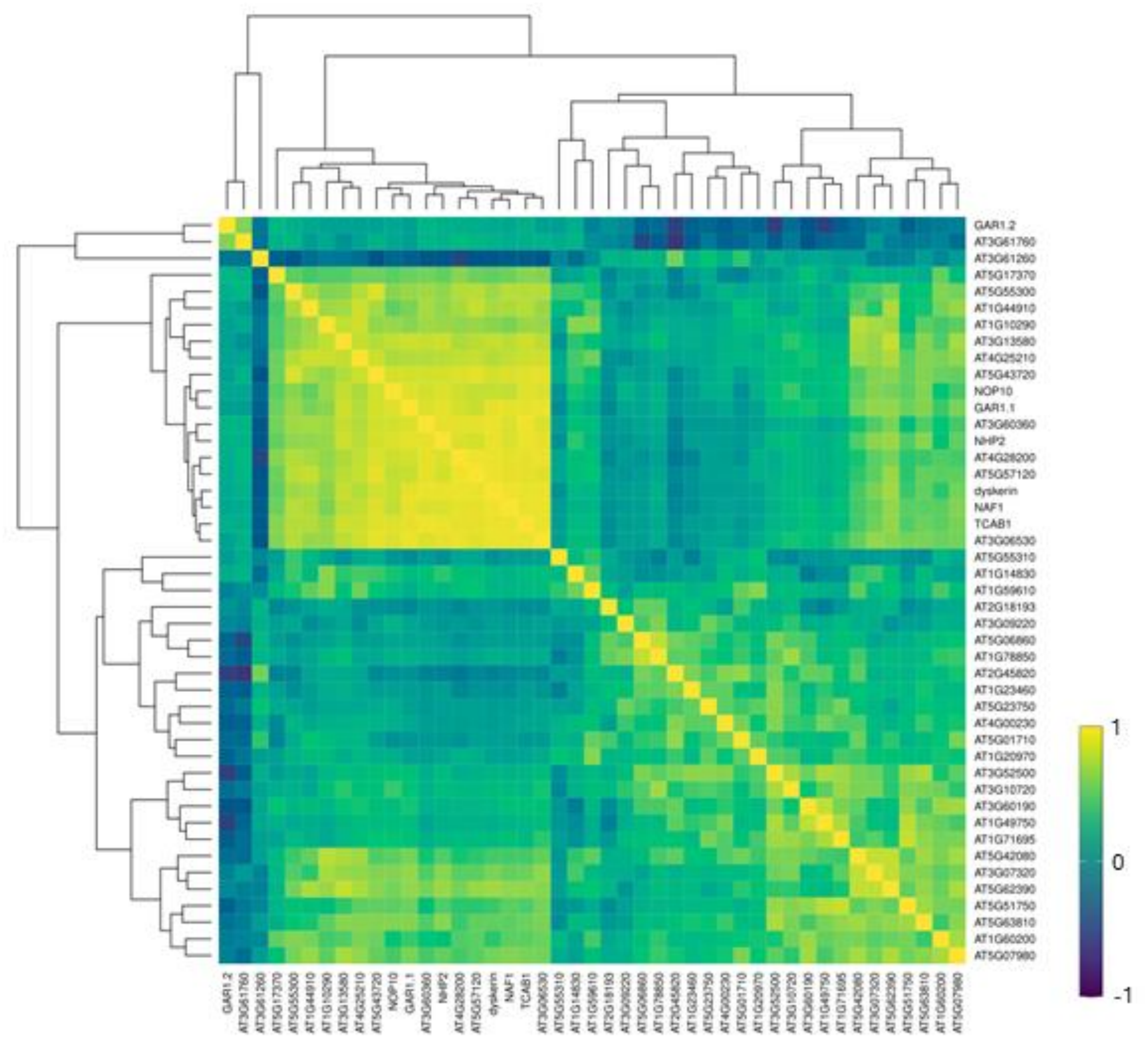
Complete heatmap of gene expression correlations using the list of putative interactors (10-fold up in proteomic pull-down). The expression values come from the EvoRepro database, from which the Spearman ρ correlation coefficient has been calculated. The euclidean distance complete linkage clustering was performed based on the correlation coefficients. The descriptions and alternative names of the genes are listed in **Supplementary Table 3**.

**Supplementary Figure 3:**
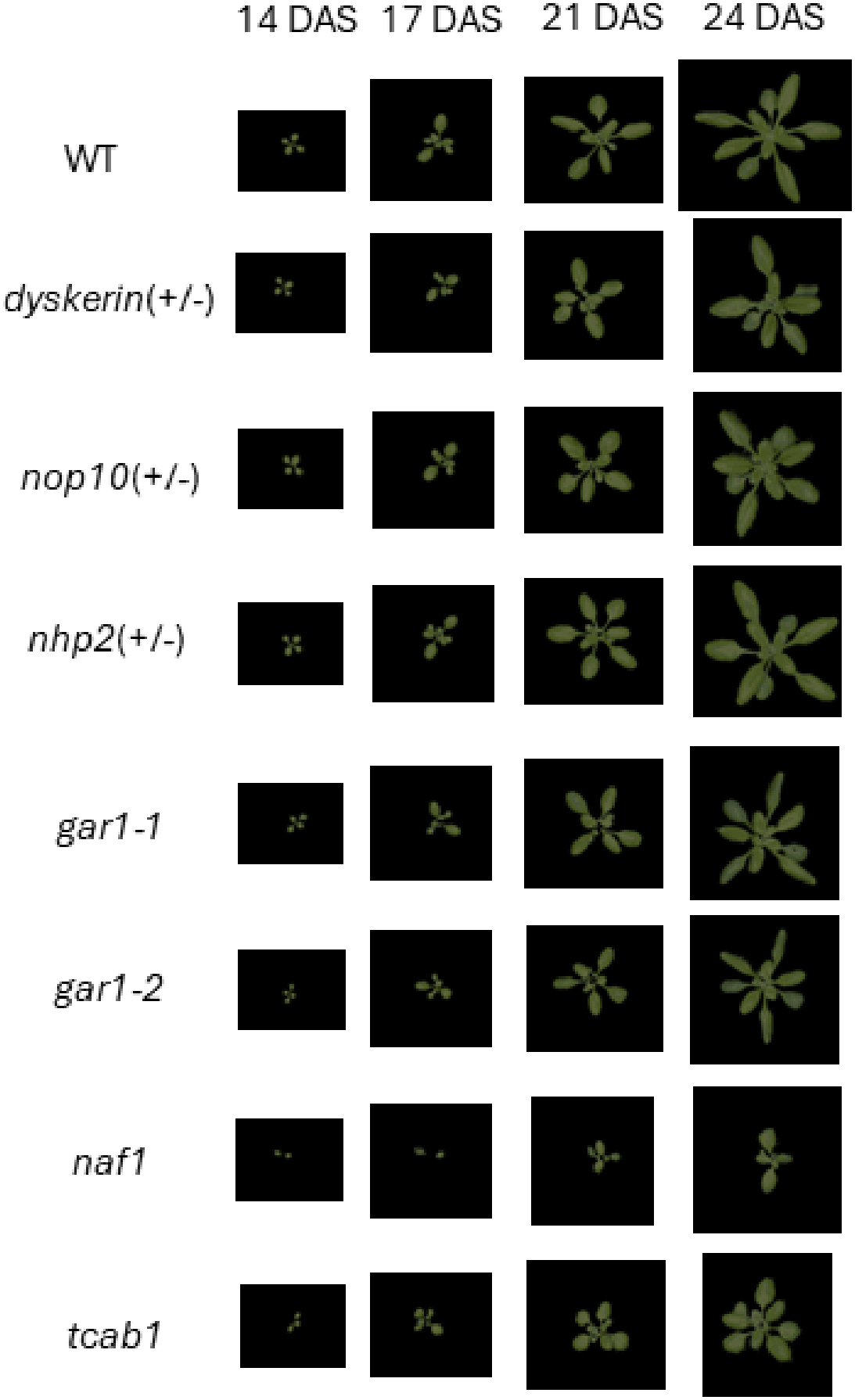
Mutant lines’ growth captured at observed time points (DAS = days after sowing). Raw phenotyping data are stored in **Supplementary** Figure 6.

**Supplementary Figure 4:**
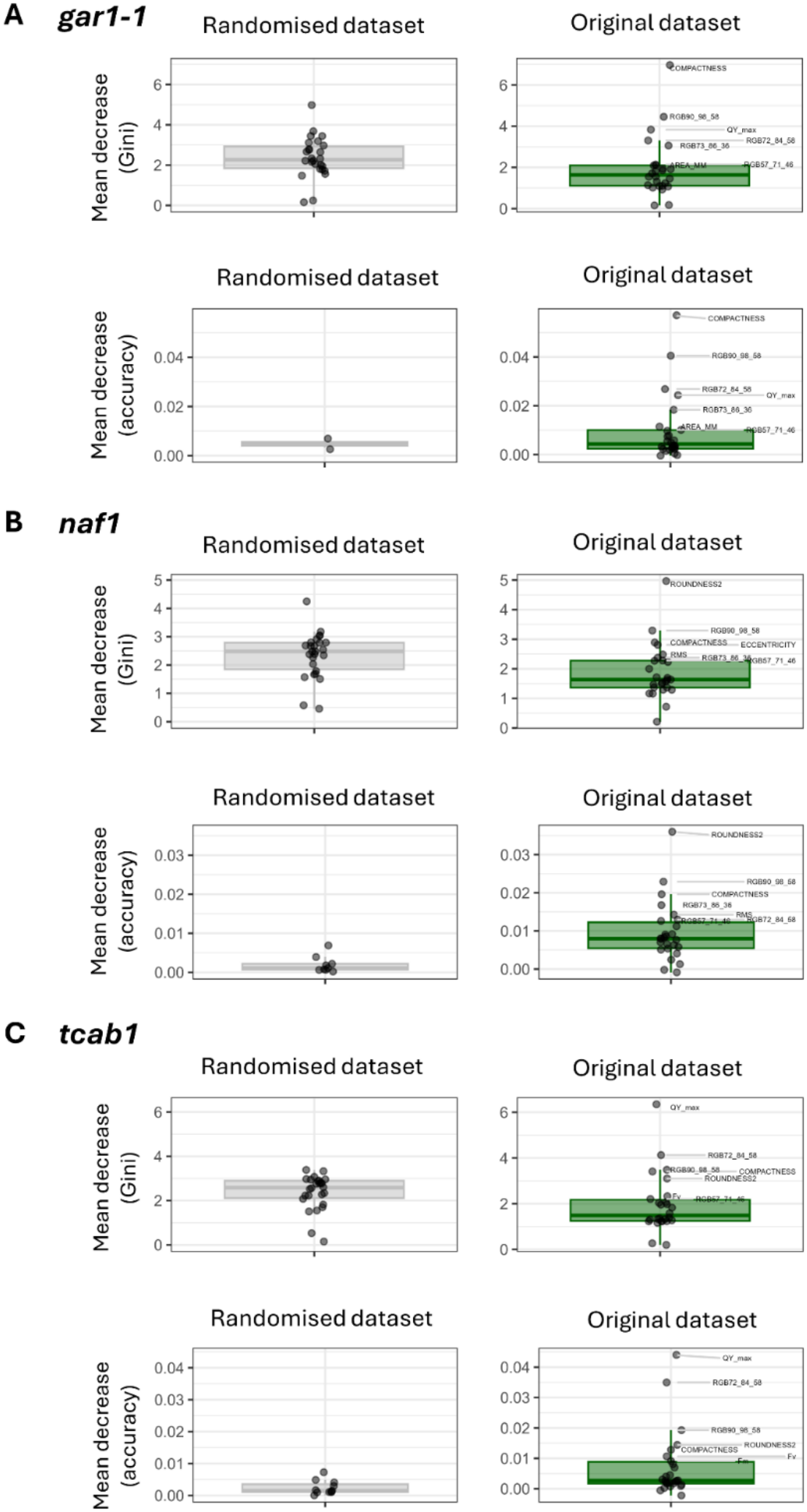
Mean decrease in Accuracy and mean decrease in Gini of models trained on true training dataset and the randomised control. **A-C** show graphs for separate models, in each case trained to distinguish mutant (written in the graph heading) and WT. In general, higher values should be expected on the true training dataset than on randomised controls since the randomised control should not involve any meaningful information for mutant/WT separation. Parameters with a higher mean decrease in Accuracy or Gini, such as Compactness, Roundness, RGB90_98_58, in the true dataset were selected for the main text figure as they have better-than-random importance scores.

**Supplementary Figure 5:**
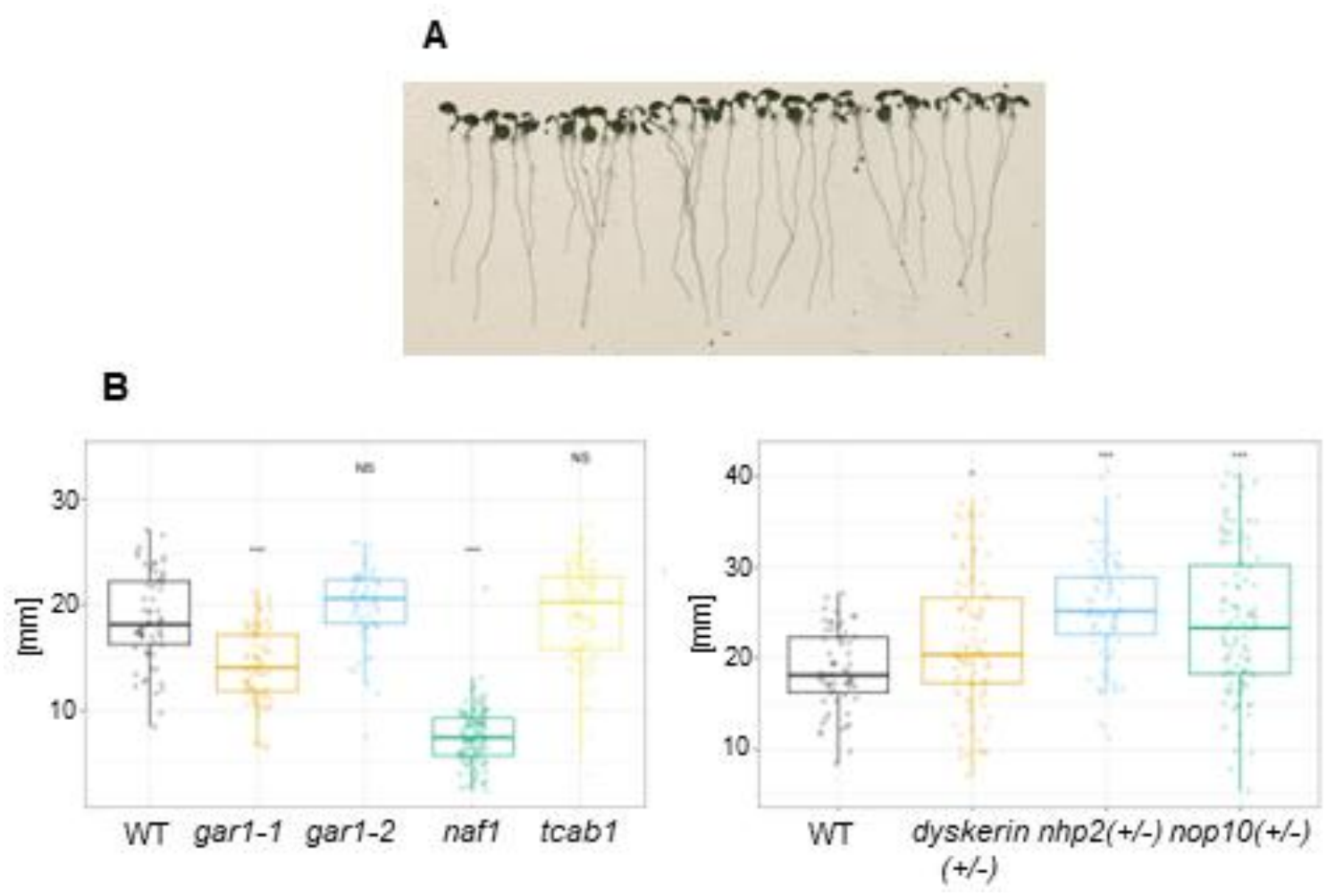
Seedling phenotype differs in root length in most of the mutant lines compared to WT. **A)** Example of seedlings grown on MS media. **B)** Root length measurement of 7-day-old seedlings shows significant shortening in *gar1* and *naf1* and significant lengthening in *dyskerin(+/-)*, *nhp2(+/-)*, *nop10(+/-)*. Comparison to WT was assessed with Kruskal–Wallis (KW-test), Wilcoxon post-hoc test, BH correction, *<0.05; **<0.01; ***<0.001.

**Supplementary Figure 6:**
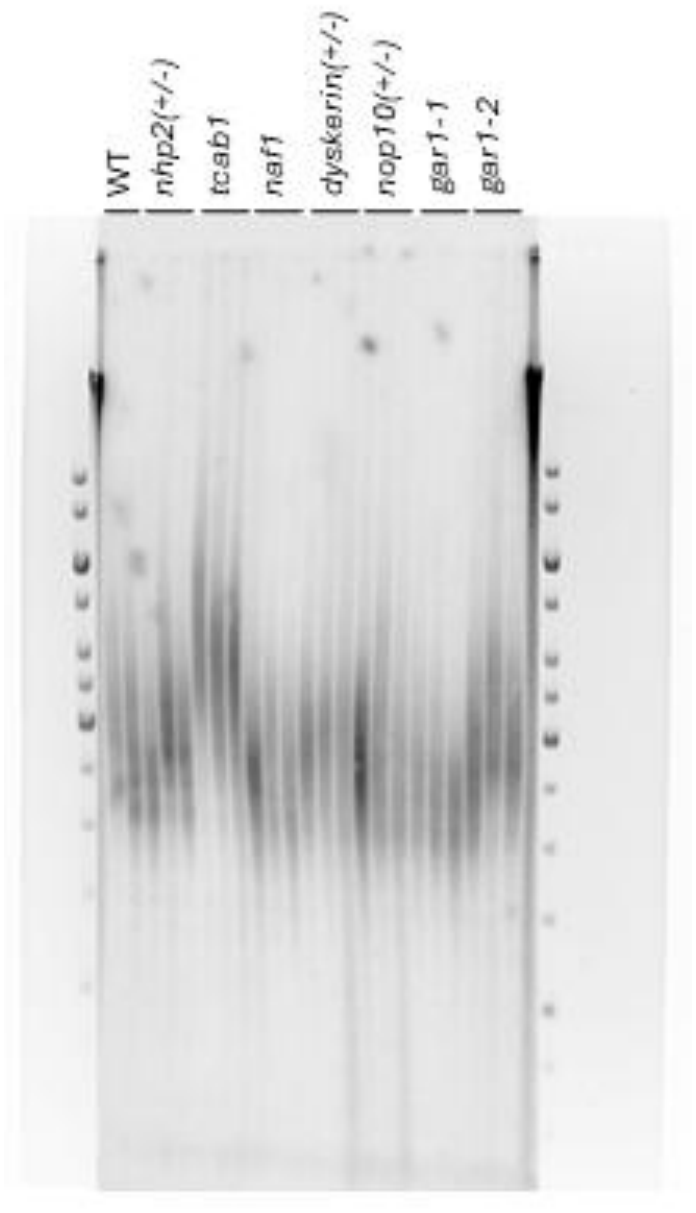
Distribution of telomere-specific hybridization signals during TRF analysis of tested genotypes, with telomeres visualised by radioactively-labelled telomeric probes. Length marker was aligned from the ethidium bromide (EtBr)-stained gel fluorogram. The leftmost and rightmost samples are non-digested sample controls. Only *tcab1* evinces significantly longer telomeres compared to WT.

**Supplementary Figure 7:**
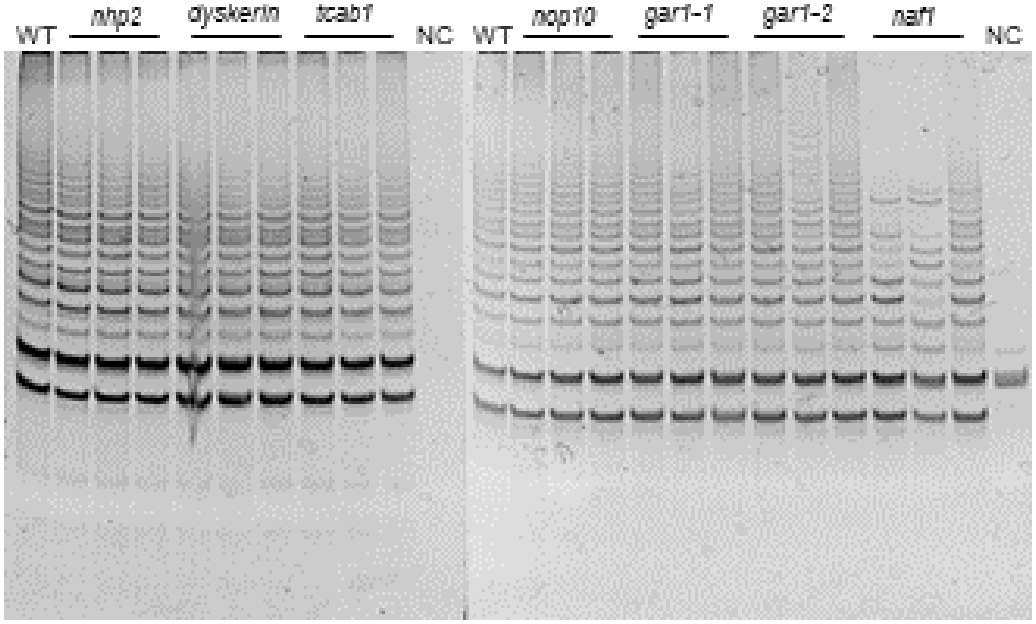
TRAP assay products separated with polyacrylamide gel electrophoresis (PAGE) and visualized in UV after GelStar™ staining. Telomerase activity is comparable to WT, with the exception of *naf1*.

**Supplementary Figure 8:**
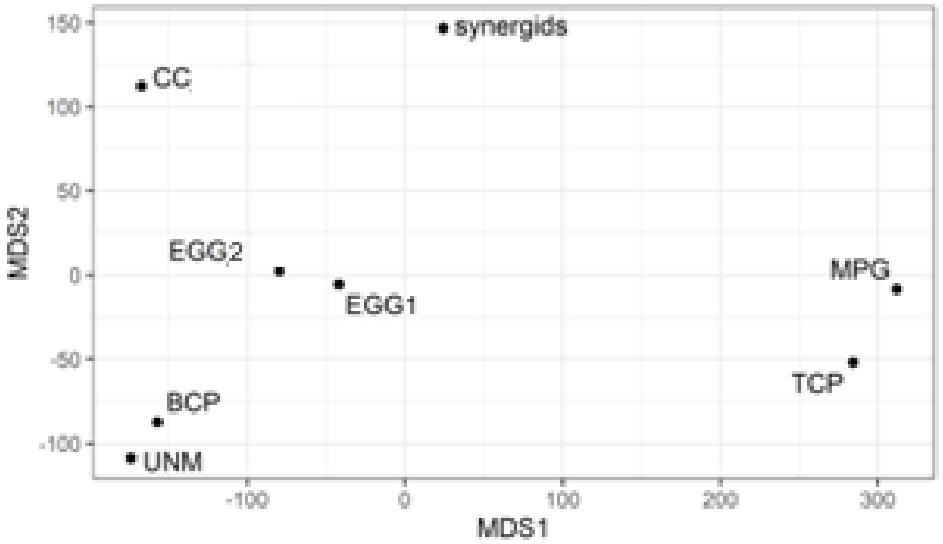
Multidimensional scaling (MDS) of GO scores for processed RNA-seq samples shows GO similarity of Egg cells coming from two different experiments Julca et al. 2021; Klodová et al. 2023; Song et al. 2020 (PRJNA490038; E-MTAB-9456). Similarity of early pollen stages (UNM, BCP) and distance from late pollen (MPG, TCP) was observed, while late pollen stages (MPG, TCP) differ. Central cell (CC), synergids (SC), egg cells (EGG), uninucleate microspores (UNM), bicellular pollen (BCP), tricellular pollen (TCP), mature pollen grain (MPG).

**Supplementary Figure 9:**
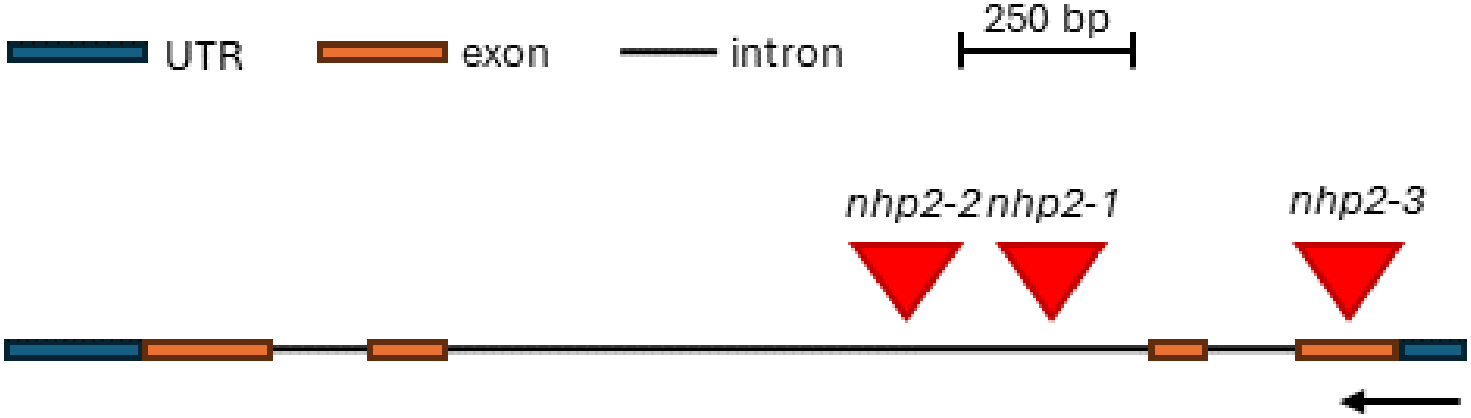
Schematic representation of *NHP2* with position of insertions in the analysed alleles.

**Supplementary Figure 10:**
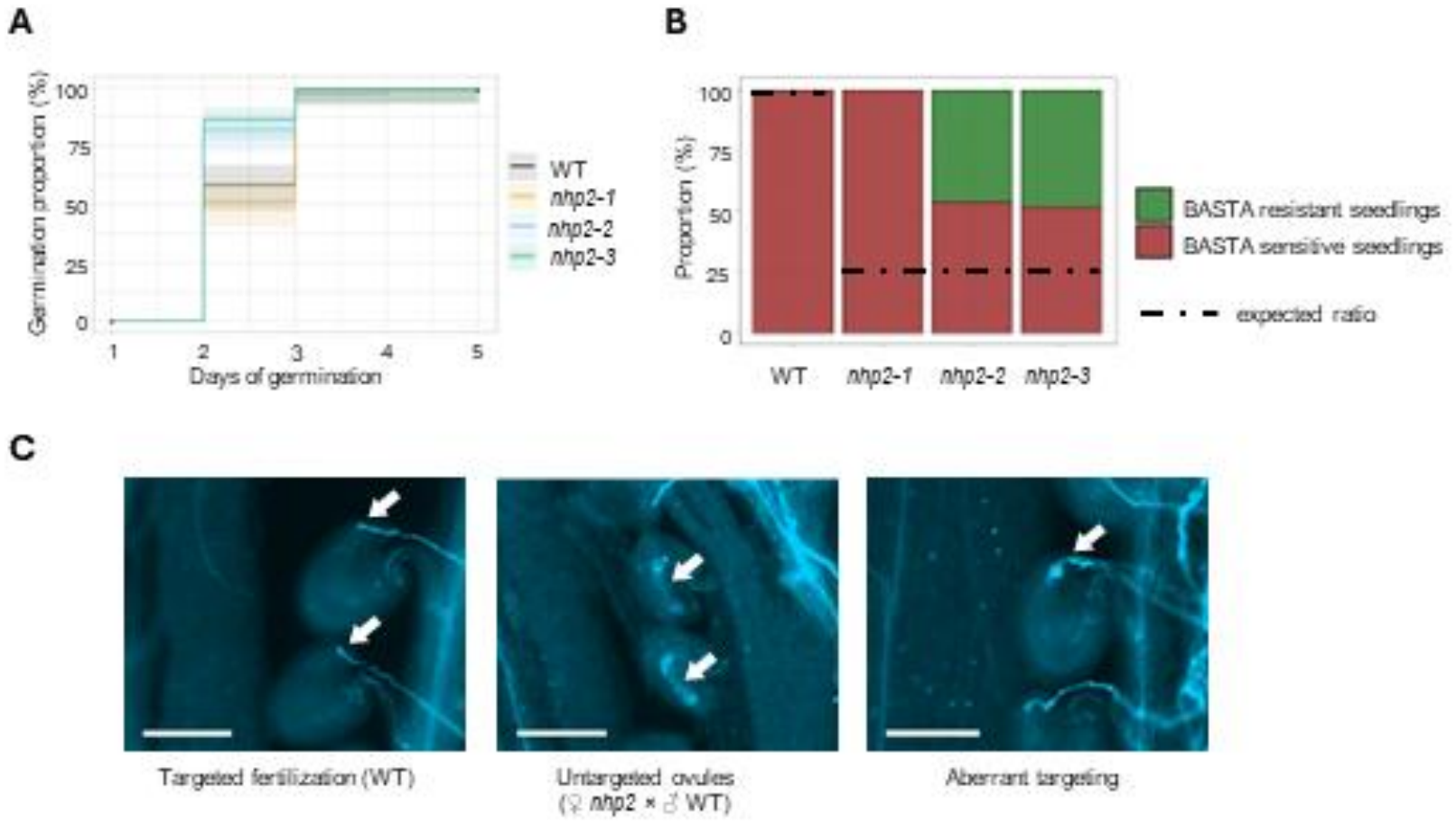
Germination and ovule targeting in *nhp2* plant mutant in three independent mutant alleles. **A)** Kaplan-Meier regression of seed germination of *nhp2(+/- )* alleles shows similar final germination. **B)** Resistance-based assay of T-DNA transmission for mutant lines differs from the Mendelian 3:1 ratio. **C)** Representative ovules of observed phenotypic defects; definition of the joined category, which was used for the modelling. White bar indicates 100 µm scale. White arrows point to major depicted differences defining the categories.

**Supplementary Figure 11:**
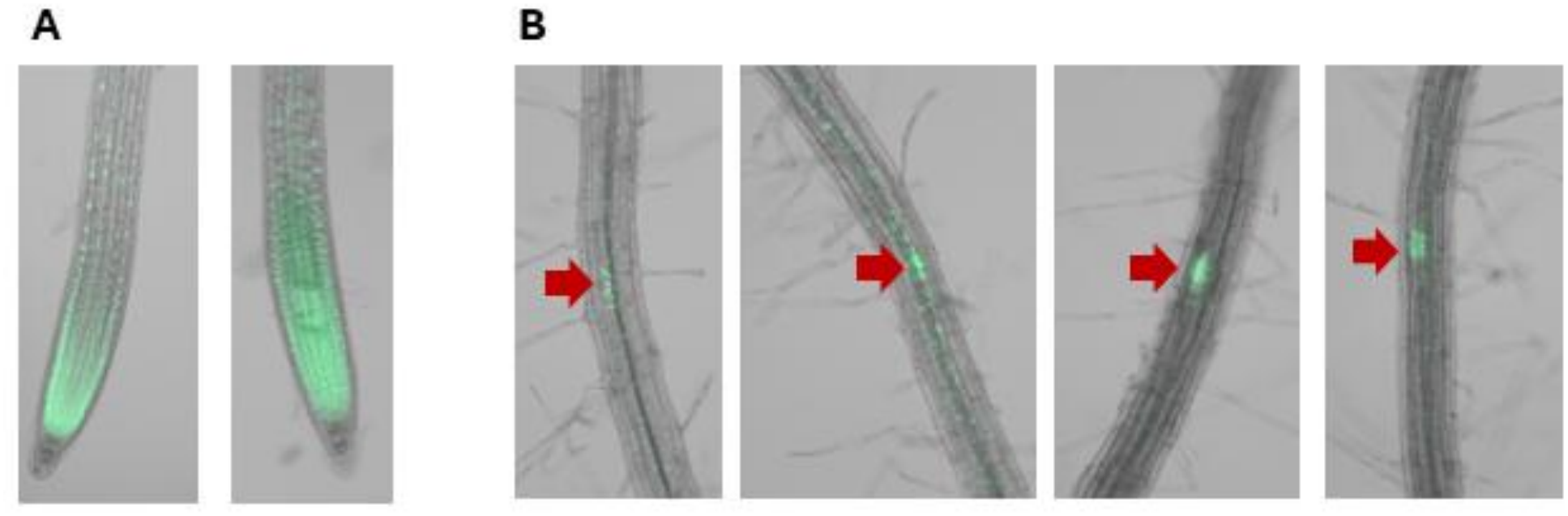
NHP2 is expressed in meristematic tissues. **A)** proNHP2:NHP2-GFP expression pattern in the root apex exhibits meristematic expression. **B)** proNHP2:NHP2-GFP signal emerges early during lateral root initiation and persists during formation of the lateral root meristem.

